# The melanoma IFNγ gene expression profile maps to a four-cell niche maintained by B cells at the intratumoural melanoma-stroma interface

**DOI:** 10.64898/2026.12.02.770774

**Authors:** N Singh, C Wagner, R Shaikhutdinova, KD Mertz, M Simon, B Sterniczky, P Tschandlp, SN Wagner, J Griss

**Affiliations:** Department of Dermatology, Medical University of Vienna, Vienna, Austria; Institute of Medical Genetics and Pathology, University Hospital Basel, Basel, Switzerland; Comprehensive Center for Inflammation and Immunity, Medical University of Vienna, Vienna, Austria

## Abstract

The ten-gene IFNγ gene expression profile (GEP) predicts response to neoadjuvant immunotherapy in melanoma, and can guide prospective treatment selection. However, as a bulk measurement, it lacks cellular and spatial resolution. Here, we used single-cell spatial transcriptomics on 272 samples from 141 primary and metastatic melanoma patients to profile 506,935 cells. Spatial co-localisation and tumour-stroma interface analyses mapped the IFNγ-GEP to a recurrent four-cell niche at the melanoma-stroma interface. Within the niche, IFNγ-responsive melanoma expressed antigen-presentation machinery, IFNγ TAMs expressed lymphocyte-recruiting chemokines, intermediate-exhausted CD8+ T cells expressed effector-associated GZMA, whereas terminally exhausted CD8+ T cells expressed IFNG. Spatial ligand-receptor analysis identified 94 interactions among niche members, including CXCL9–CXCR3-mediated recruitment, CXCL16–CXCR6-associated T-cell positioning and PD-L1/PD-L2–PD-1 inhibitory signalling, suggesting concurrent immune engagement and potentially reactive local inhibition. Intratumoural B-cell infiltration correlated with 23.3-fold greater IFNγ niche density, higher inferred interaction output and higher mean interface IFNγ-GEP scores (0.133 in B-poor versus 0.410 in B-rich cores). After B cell depletion via anti-CD20 therapy, bulk IFNγ-GEP declined in five of six patients, and paired single-cell profiles from three patients showed reduced proportions of IFNγ-responsive melanoma and exhausted CD8⁺ T cells. In an independent immunotherapy cohort, adding B cell abundance improved response prediction by the IFNγ-GEP, with the highest response rate observed when both measures were high (80%; 4/5 patients). Together, these findings resolve the IFNγ-GEP into a tumour-stroma interface-associated multicellular niche and link its abundance and transcriptional output to B-cell infiltration.

## Introduction

Neoadjuvant immune checkpoint blockade has become the standard of care for resectable stage III melanoma [1]. Identifying patients likely to benefit most from these regimens has become a central question. An IFNγ-associated gene expression profile (GEP) covering antigen presentation, chemokine expression, and cytotoxic activity has been shown to predict response to PD-1 blockade across multiple tumour types, including melanoma [2, 3]. In the neoadjuvant setting, Reijers *et al.* showed that patients with high baseline IFNγ scores achieve higher pathologic response rates at 89% versus those with low scores at 49% [4]. Subsequently, a related 10-gene version of this score was able to successfully differentiate patients benefiting from neoadjuvant immunotherapy in a prospective clinical trial [5]. Similarly, Hoeijmakers *et al.* showed that high IFNγ-GEP identified patients with 100% major pathologic response and longer event free survival in the five-year follow-up data from the PRADO melanoma trial testing neoadjuvant ipilimumab plus nivolumab [6]. However, these are bulk measurements which do not resolve which cells produce, respond to, or sustain the IFNγ-GEP.

Single-cell RNA-sequencing (scRNA-seq) studies have identified several likely contributors to the IFNγ-GEP, spanning melanoma cells, T cells, and macrophages: melanoma cells can adopt an antigen-presentation state defined by IFNγ-responsive and MHC II genes [7, 8]; CD8+ T-cells co-expressing IFNγ and checkpoint receptors were most responsive to PD-1 blockade [9, 10]; and CXCL9-producing macrophages can recruit these T-cells and are required for checkpoint blockade efficacy [11, 12]. However, because these observations derive from dissociated tissue, it remains unclear whether these cell types are spatially organised and form functional units, or randomly scattered within the tumour.

We and others have shown that B cells and peri-tumoural tertiary lymphoid structures (TLS) predict response to immunotherapy [13–16]. In a clinical trial in stage IV melanoma, we observed that B-cell depletion was accompanied by reduced tumour-associated inflammation and CD8+ T-cell abundance [13]. However, whether B-cell infiltration is associated with IFNγ-responsive cell states remains unclear.

Here, we use spatial transcriptomics to profile the melanoma tumour microenvironment (TME) at single-cell level. Integrating cell-type co-localisation, tumour-stroma interface detection, and spatially restricted ligand-receptor analyses, we decompose the clinically deployed bulk IFNγ-GEP into a four-cell niche at the intratumoural melanoma-stroma interface. We show that B cell infiltration is associated with the density and signalling output of this niche, and that B-cell depletion collapses it, reducing the IFNγ-GEP.

## Results

To resolve the cellular organisation underlying the IFNγ-GEP in melanoma, we spatially profiled 272 tissue microarray (TMA) cores from 141 patients (59 primary, 82 metastases) using the 10x Genomics Xenium 5K platform targeting 5,051 genes (Fig. 1A; Supplementary Tables 1-3). After segmentation, quality control, reference-based deconvolution, and transcript spillover correction, 506,935 cells were retained (Supplementary Figs. 1-2) [17–20]. Clustering resolved 11 major cell types (Fig. 1B; Supplementary Table 4) and annotations were validated by canonical marker expression, subcellular localisation of selected transcripts, and 91-99% concordance with scRNA-seq reference-derived annotations (Fig. 1C; Supplementary Fig. 2).

**Figure 1:**
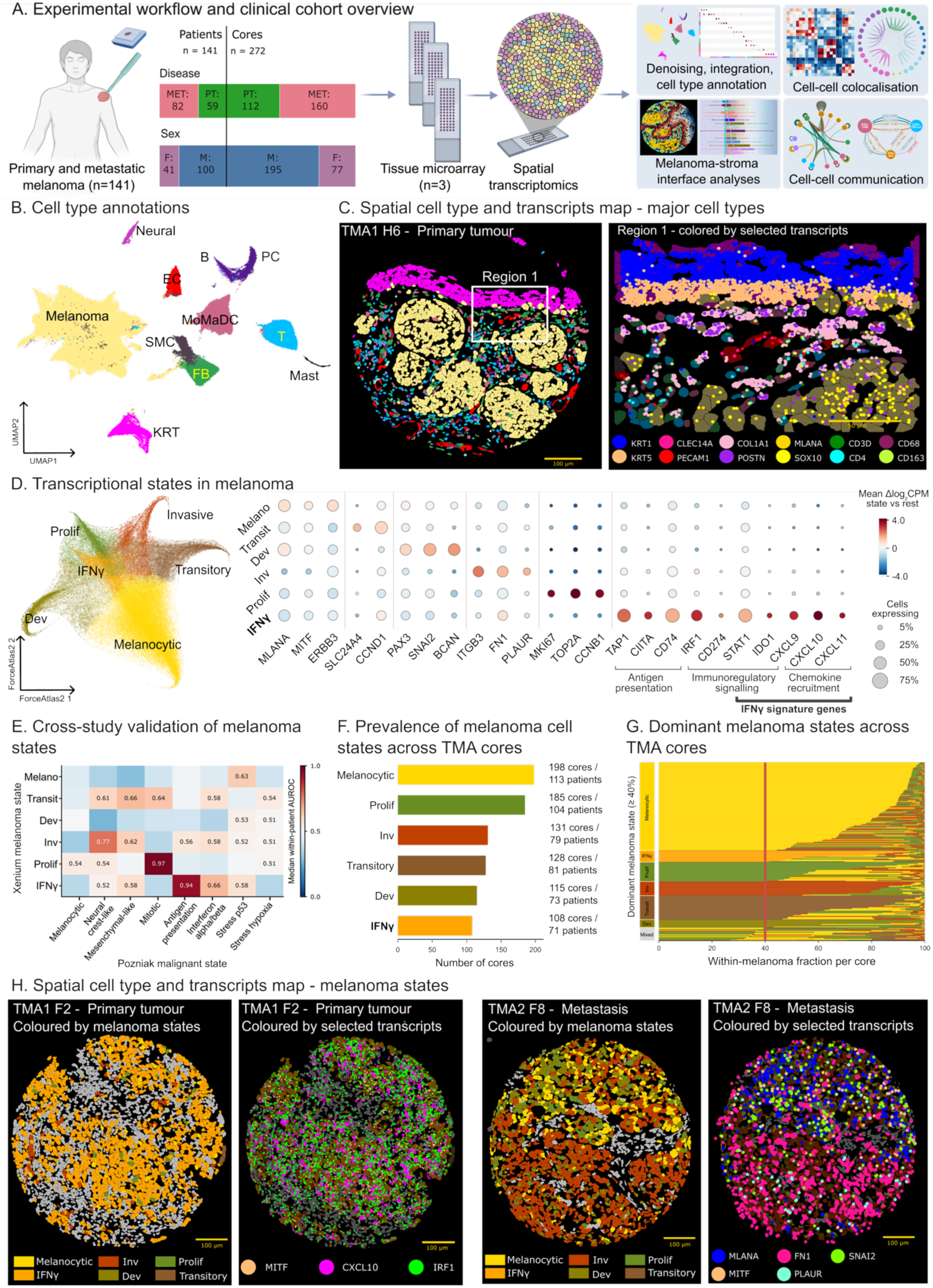
Spatial transcriptomics resolves six melanoma transcriptional states, including an IFNγ responsive programme. **A.** Study design and analytical workflow. Stacked bars show cohort distribution by clinical stage and sex. **B.** UMAP embedding of 506,935 cells coloured by broad cell-types. **C.** Spatial map of a representative primary tumour core (TMA1 H6) coloured by cell type (left), with high-magnification insets (right) showing the subcellular localisation of key transcripts. Scale bars, 100 µm and 50 µm. **D.** Force-directed representation of melanoma cells in cNMF programme-usage space coloured by assigned transcriptional state (left). Right, expression of canonical markers and IFNγ-associated genes across the six states. Paired contrasts pooled melanoma cells from 194 cores across 99 patients for Melanocytic, 106 cores across 54 patients for Transitory, 89 cores across 45 patients for Developmental, 107 cores across 54 patients for Invasive, 95 cores across 49 patients for IFNγ-responsive and 180 cores across 92 patients for Proliferative melanoma. Patients were the units of inference. **E.** Cross-study correspondence between Xenium melanoma programmes and malignant-cell states in the Pozniak atlas. Values are median within-patient one-versus-rest AUROCs; 0.5 indicates no discrimination. **F.** Number of cores containing each melanoma state, defined by presence as at least five cells of that state within a core. Labels indicate the number of cores and patients. **G.** Melanoma-state composition across 202 TMA cores from 112 patients with ≥50 melanoma cells. **H.** Spatial maps of representative primary (TMA1 F2) and metastatic (TMA2 F8) cores coloured by melanoma state and selected state-defining marker gene transcripts. Scale bars, 100 µm. PT, primary tumour; MET, metastasis; UMAP, Uniform Manifold Approximation and Projection; Prolif, proliferating melanoma; Dev, developmental melanoma; Melano, melanocytic melanoma; Inv, invasive melanoma; Transit, transitory melanoma; IFNγ, IFNγ-responsive melanoma; B, B cells; EC, endothelial cells; FB, fibroblasts; KRT, keratinocytes; MoMaDC, monocytes, macrophages and dendritic cells; PC, plasma cells; SMC, smooth muscle cells; T, T-cells; TMA, tissue microarray.

### Melanoma cells map to six transcriptional states, including an externally validated IFNγ-responsive state

In order to arrive at a more fine-grained characterisation of melanoma cell types, we used consensus non-negative matrix factorisation (cNMF) [21], and identified six recurrent states: Melanocytic, Transitory, Developmental, Invasive, Proliferative, and IFNγ-responsive (Fig. 1D; Supplementary Tables 5-6). The IFNγ-responsive state was distinguished by a programme covering antigen presentation (TAP1, CIITA, CD74), immunoregulatory signalling (IRF1, CD274, STAT1, IDO1), and chemokine recruitment (CXCL9, CXCL10, CXCL11). Three of the six states could be reproduced in the independent data by Pozniak *et al.*, where IFNγ-responsive melanoma mapped to the antigen-presentation programme ([7]; Fig. 1E; Supplementary Fig. 3A; Supplementary Tables 7-8). The IFNγ melanoma state therefore expresses five components of the ten-gene IFNγ-GEP: STAT1, IDO1, CXCL9, CXCL10 and CXCL11, thereby linking this melanoma-cell state to the established bulk biomarker.

We next assessed how broadly these states were represented across cores; IFNγ Mel was present in 108 cores from 71 patients, indicating that this programme was represented across multiple tumours rather than confined to isolated cores (Fig. 1F). The overall composition varied across cores; of 272 cores, 187 had a dominant state comprising ≥40% of melanoma cells, with IFNγ-responsive cells forming part of heterogeneous melanoma microenvironments (Fig. 1G). The distribution of IFNγ melanoma and its dominant context did not correlate with sex or disease stage (Supplementary Fig. 3B). Representative primary and metastatic cores illustrate the spatial distribution of melanoma states and their associated transcripts (Fig. 1H). Together, these findings identify a recurrent IFNγ-responsive melanoma programme with distinct inflammatory output whose occurrence extends beyond tumours in which it is the dominant melanoma state.

### Complementary IFNγ-associated programmes occur in myeloid and CD8+ T-cell states

To identify immune-cell populations associated with IFNγ-responsive melanoma cells and contributing to the bulk IFNγ-GEP, we characterised the TME in further detail. Lineage-restricted cNMF revealed 23 TME cell types across myeloid/dendritic cell (DC), fibroblast, T/NK and B-cell/plasma-cell compartments (Fig. 2A; Supplementary Fig. 3C; Supplementary Tables 4-6) [21]. Among these, three cell states showed prominent, complementary expression of IFNγ-GEP genes: IFNγ-responsive tumour-associated macrophages (IFNγ TAMs), and two CD8+ T cell states (Fig. 2A).

**Figure 2:**
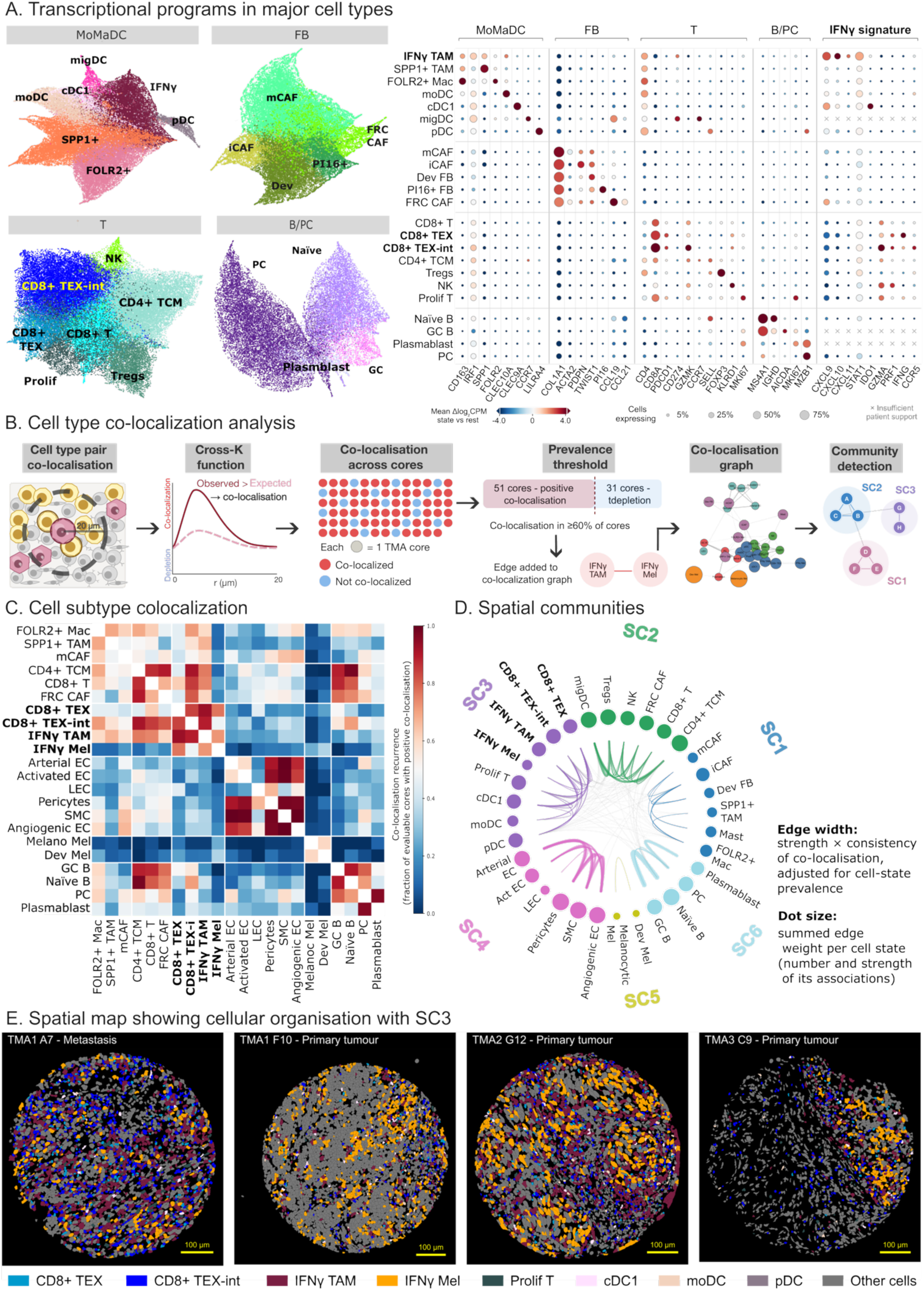
Recurrent short-range co-localisation defines spatial communities in melanoma. **A.** Left, UMAP projections of the TME states within the myeloid/DC, fibroblast, T/NK, and B/plasma-cell compartments, coloured by assigned state. Right, canonical cell state markers, and the nine measured genes of the clinical ten-gene IFNγ-GEP. Crosses indicate insufficient patient support (<10) for the corresponding signature-gene. **B.** Schematic of the pairwise Cross-K co-localisation analysis, graph-construction, and community detection workflow. **C.** Pairwise co-localisation of selected cell states. Colour shows co-localisation recurrence, calculated as the fraction of evaluable cores with positive short-range Cross-L excess for each cell-state pair. **D.** Cohort-level graph of the 115 retained edges connecting 32 cell states, partitioned into six spatial communities (SC1-SC6) by consensus Leiden community detection. **E.** Representative spatial maps of four representative cores. Cells belonging to SC3 are coloured by cell state; other cells are grey. Colours indicate cell-state membership, not local neighbourhood assignments. Scale bars, 100 µm. UMAP, Uniform Manifold Approximation and Projection; DC, dendritic cell; GC, germinal centre; PC, plasma cell; SC, spatial community; TAM, tumour-associated macrophage; TME, tumour microenvironment.

IFNγ TAMs were characterised by an interferon-response programme. CD8+ terminally exhausted T-cells (CD8+ TEX) showed a terminally exhausted programme marked by PDCD1, HAVCR2, LAG3, TOX and TIGIT, whereas CD8+ intermediate-exhausted T-cells (CD8+ TEX-int) showed prominent GZMK and GZMA expression along with exhaustion-associated receptors (Supplementary Fig. 3C). These cells also expressed complementary components of the IFNγ-GEP: IFNγ TAMs expressed chemokine and immunoregulatory components, including CXCL9, CXCL10, CXCL11 and IDO1, while CD8+ TEX-int and CD8+ TEX expressed IFNG and cytotoxic effectors GZMA and PRF1, with stronger GZMA enrichment in TEX-int and IFNG enrichment in TEX (Fig. 2A, right). Together with IFNγ Mel, these immune cell states therefore provide a multicellular basis for the bulk IFNγ-GEP, comprising IFNG-producing T-cells, and myeloid and melanoma cells expressing downstream response programmes.

### Recurrent cell-type co-localisation reveals an IFNγ spatial community

We next assessed whether these cell types occupy the same local tissue environment using Cross-K L-functions [22, 23] (Fig. 2B; Supplementary Fig. 4A-E). We built a cohort-wide network in which cells were connected when they repeatedly showed pairwise co-localisation across cores (Fig. 2C; Supplementary Table 9). Of all the cell states examined, 32 formed a connected network comprising 115 recurrent co-localisation associations (Supplementary Fig. 4F). These could be grouped into six spatial communities, representing sets of cells that repeatedly occupied the same local tissue neighbourhoods (Fig. 2D; Supplementary Fig. 4F; Supplementary Table 10). IFNγ Mel, IFNγ TAM, CD8+ TEX-int and CD8+ TEX belonged to the same community, SC3, together with proliferating T-cells (Prolif T), type 1 conventional DCs (cDC1), monocyte-derived DCs (moDC), and plasmacytoid DCs (pDC) (Fig. 2D-E; Supplementary Fig. 5). The remaining communities included stroma consisting of SPP1+ TAMs and matrix-remodelling cancer-associated fibroblasts (mCAF) (SC1), a community containing CD4+ central memory T-cells (TCM) with fibroblastic reticular cell-like cancer-associated fibroblasts (FRC CAFs) (SC2), a perivascular community (SC4), melanoma parenchyma (SC5), and a B-cell/plasma-cell community (SC6) (Fig. 2D). Therefore, the four cell states expressing complementary components of the IFNγ-GEP converged within the same spatial community, linking their transcriptional programmes to recurrent physical co-localisation.

### IFNγ-associated states form compact four-cell configurations at the intratumoural melanoma-stroma interface

To determine if the constituent cells belonging to the IFNγ spatial community converge at a shared location within the tissue, we used the melanoma-stroma interface as a common reference across TMA cores. Each cell’s signed distance to this interface was measured, where negative values represent areas within the melanoma infiltrate, and positive values represent areas within the stroma. We further defined the area −30 to +30 µm as the interface zone (Fig. 3A; Supplementary Fig. 6), resulting in a consistent spatial reference.

**Figure 3:**
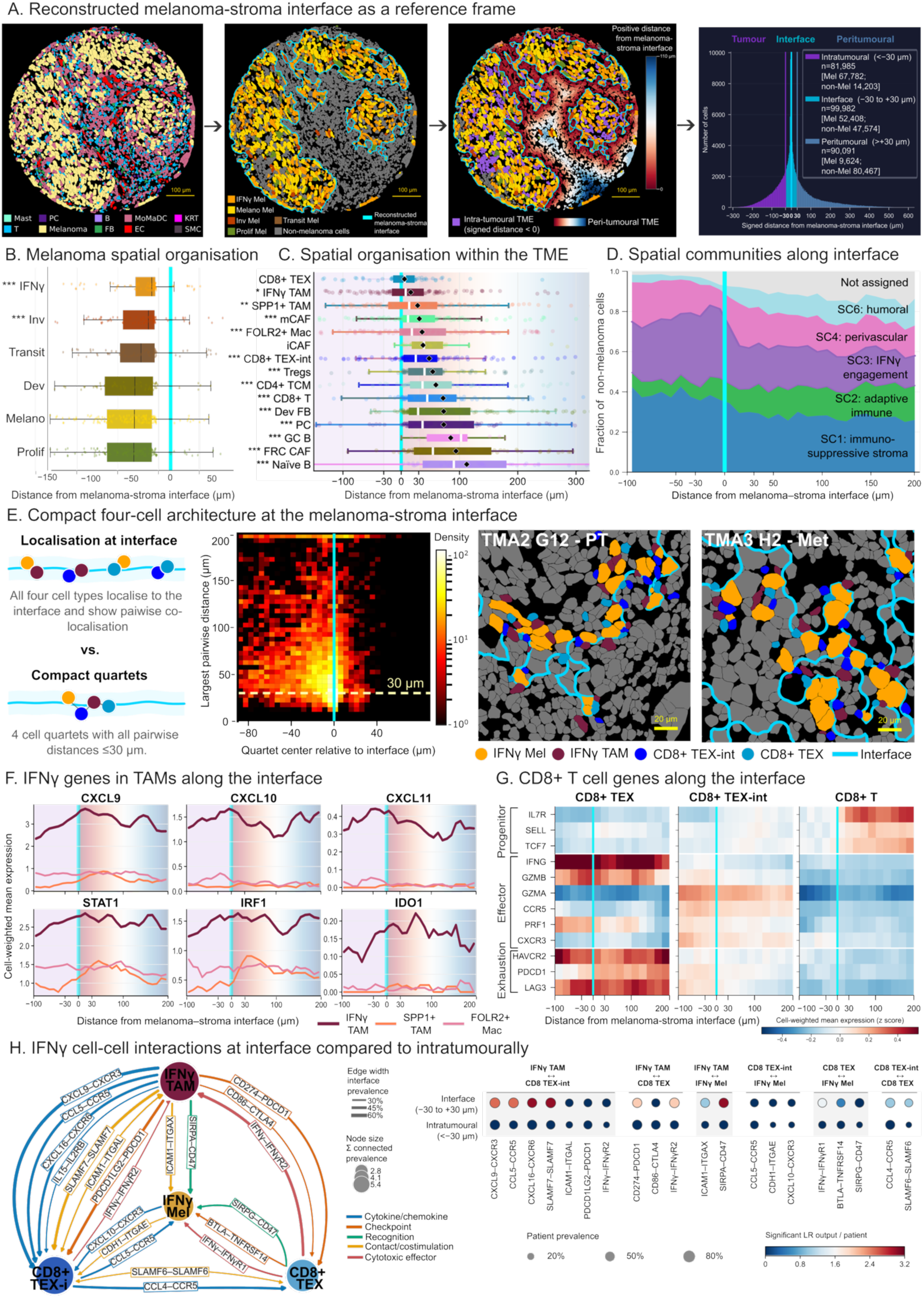
The IFNγ niche forms a compact multicellular unit at the melanoma-stroma interface. **A.** Reconstruction of the melanoma–stroma interface and signed-distance reference frame. Representative maps show major cell types, melanoma states with reconstructed boundaries, and cell positions relative to the interface. Histogram shows the distribution of eligible cells across compartments (intratumoural, < −30 µm; interface, −30 to +30 µm; peritumoural, > +30 µm). n=169 cores, 106 patients. **B.** Signed-distance distributions for the six melanoma states; 144 cores from 94 patients. Melanoma-state inference accounts for dominant melanoma context and disease stage, with patient-level dependence handled by a random intercept. **C.** Signed-distance distributions for selected TME states; 168 cores from 105 patients. TME-state inference is adjusted for disease stage and accounts for repeated cores within patients. **D.** Spatial community composition across the melanoma-stroma interface, as a fraction of non-melanoma cells per 10 µm bin; n=167 cores, 106 patients. **E.** Left, schematic of four-state quartet architecture centred on IFNγ Mel anchors and their nearest IFNγ TAM, CD8+ TEX-int and CD8+ TEX partners. Middle, quartet counts stratified by distance from the interface and maximum pairwise separation. Right, representative spatial maps of compact quartets at the interface. n=5,260 interface and 2,139 intratumoural configurations from 105 cores/72 patients. Scale bars, 20 µm. **F.** Cell-weighted IFNγ-response gene-expression profiles across melanoma-stroma interface for three macrophage states. **G.** expression of progenitor-, effector- and exhaustion-associated genes in CD8+ T cell states across the melanoma-stroma interface. **H.** Spatially supported ligand-receptor interactions between IFNγ niche members at the interface zone (−30 to +30 µm). Left, network diagram; right, companion dotplot comparing the same interactions at the interface and intratumourally.

Among the melanoma-cell states, IFNγ Mel was closest to the melanoma-stroma interface (omnibus likelihood-ratio test χ²(5) = 28.2, P = 3.3 × 10⁻⁵; Fig. 3B; Supplementary Table 11). Among TME states, CD8+ TEX and IFNγ TAM occupied near-interface positions (adjusted means 5.6 µm, q=0.49 versus zero, and 16.4 µm, q=0.012; Fig. 3C). SPP1+ TAMs and mCAFs occupied intermediate positions, conventional T-cell states were more stromal, and Naïve B-cells, germinal-center B-cells (GC B), FRC CAFs were most distal; CD8+ TEX-int showed a more stromal position than the other IFNγ spatial community-associated states, but its positioning varied across cores (mean 48.0 µm; core-median interquartile range, +3.9 to +61.8 µm), with 42.4% of core medians falling within the interface zone (Supplementary Table 12). As expected, at the spatial community level, the relative abundance of IFNγ community-associated TME states was highest immediately inside the melanoma boundary, accounting for 34.4-35.4% of non-melanoma cells across bins ranging from −40 to 0 µm, with a maximum at −15 µm. The community was enriched within the interface zone relative to symmetric flanking regions (+3.6 percentage points, P=1.1×10⁻⁴; Fig. 3D; Supplementary Table 13). This suggests that the tumour-stroma interface is the region where all four cell types key to the IFNγ signature co-localise.

To go beyond pairwise colocalisation which form the basis for spatial communities, we next examined whether IFNγ Mel, IFNγ TAM, CD8+ TEX-int and CD8+ TEX cells are positioned together in compact four-cell configurations. We defined these configurations comprising an IFNγ Mel anchor and its nearest IFNγ TAM, CD8+ TEX-int and CD8+ TEX partners within the same core (Fig. 3E; Supplementary Table 14). Compact quartets, requiring all six centroid-to-centroid distances to be ≤30 µm, were more frequent at the tumour-stroma interface than intratumourally (17.3% versus 9.1%; Fig. 3E). The interface localization of the IFNγ niche, comprising IFNγ Mel, IFNγ TAMs, CD8+ TEX-int and CD8+ TEX, was therefore evident at three scales: positioning of individual cell types, compact four-cell configurations, and the broader spatial community.

### The four-state IFNγ niche shows complementary transcriptional and ligand-receptor interactions

We next asked how the expression of IFNγ-associated genes varied with distance from the melanoma-stroma interface. The IFNγ-TAM response programme (CXCL9, CXCL10, CXCL11, IRF1, STAT1 and IDO1) was enriched at the interface (q=0.003) (Fig. 3F; Supplementary Table 15). These genes perform complementary functions: CXCL9, CXCL10 and CXCL11 encode chemokines that attract CXCR3-expressing lymphocytes [12], while STAT1 and IRF1 contribute to IFNγ-induced transcription of IDO1 [24], which encodes an IFNγ-inducible enzyme that can limit T-cell proliferation through tryptophan catabolism [25, 26]. Five of these six genes are components of the clinical IFNγ-GEP. Enrichment of this programme therefore links the signature to a macrophage response concentrated at the melanoma-stroma interface, covering both lymphocyte recruitment and potentially reactive inhibitory feedback.

To place the niche-associated T-cell programmes in context, we compared CD8+ TEX-int and CD8+ TEX with the CD8+ T states across the melanoma-stroma interface. IL7R, SELL and TCF7, associated with T-cell maintenance, lymphoid homing, and memory/progenitor state maintenance, respectively, were highest in CD8+ T state in distal stroma [9, 27–29] (Fig. 3G). In contrast, CD8+ TEX-int showed stronger GZMA expression compared to other CD8+ states, with effector- and exhaustion-associated programmes showing highest expression intratumourally and declining towards the interface and distal stroma (Fig. 3G). CD8+ TEX showed higher IFNG expression, with PDCD1, HAVCR2 and LAG3 across the entire distance range, whereas PRF1 expression declined towards distal stroma. However, these differences did not reach significance (Fig. 3G) [30, 31]. Together with the IFNγ-TAM response programme, these patterns link the IFNγ-GEP to an interface IFNγ niche characterised by both immune engagement and potentially reactive exhaustion.

We then asked whether these transcriptional programmes were accompanied by spatially supported communication between the four niche states. Compartment-resolved ligand–receptor analysis identified a set of 94 interactions linking the IFNγ niche populations through pathways involved in T-cell recruitment, local positioning and regulation (Fig. 3H; Supplementary Fig. 7E; Supplementary Table 16-17). For example, CXCL9-CXCR3 and CCL5-CCR5 are involved recruiting T-cells to tumours [12, 32], while CXCL16-CXCR6 signalling is involved in positioning cytotoxic T-cells near antigen-presenting cells that support their survival [33]. SLAMF7 promotes stable contacts between activated CD8+ T-cells and supports cytotoxic effector responses [34], and ICAM1 binding to LFA-1, whose αL subunit is encoded by ITGAL, supports adhesion and T-cell co-stimulation [35]. Alongside these potentially supportive interactions, PDCD1LG2–PDCD1, CD274–PDCD1 limit T-cell responses through reduced proliferation, cytokine production, and costimulation [36, 37], while CTLA-4 can reduce CD28-mediated costimulation by removing CD80 and CD86 from antigen-presenting cells [38]. Together, these predicted interactions suggest that the spatially colocalised cellular sources of the IFNγ-GEP show complementary mechanisms for attracting and supporting T-cells while restraining their activity, consistent with an immune-engaged but locally suppressed niche.

### Cellular and spatial organisation of the IFNγ-GEP is reproduced in an independent melanoma spatial cohort

To determine whether the IFNγ niche was reproducible beyond our discovery cohort, we reanalysed an external melanoma Xenium dataset comprising 1,003,604 cells from 39 cores and 29 patients ([39]; Fig. 4A). Reference-based label transfer recovered the four niche-associated states. The IFNγ signature showed a corresponding cellular expression pattern to our dataset: IFNγ Mel and IFNγ TAM expressed chemokine and downstream response components, whereas CD8+ TEX-int and CD8+ TEX expressed IFNG and cytotoxic components (Supplementary Fig. 8A; Supplementary Table 18). The complementary cellular sources of the IFNγ-GEP were therefore reproduced in an independent patient cohort.

**Figure 4:**
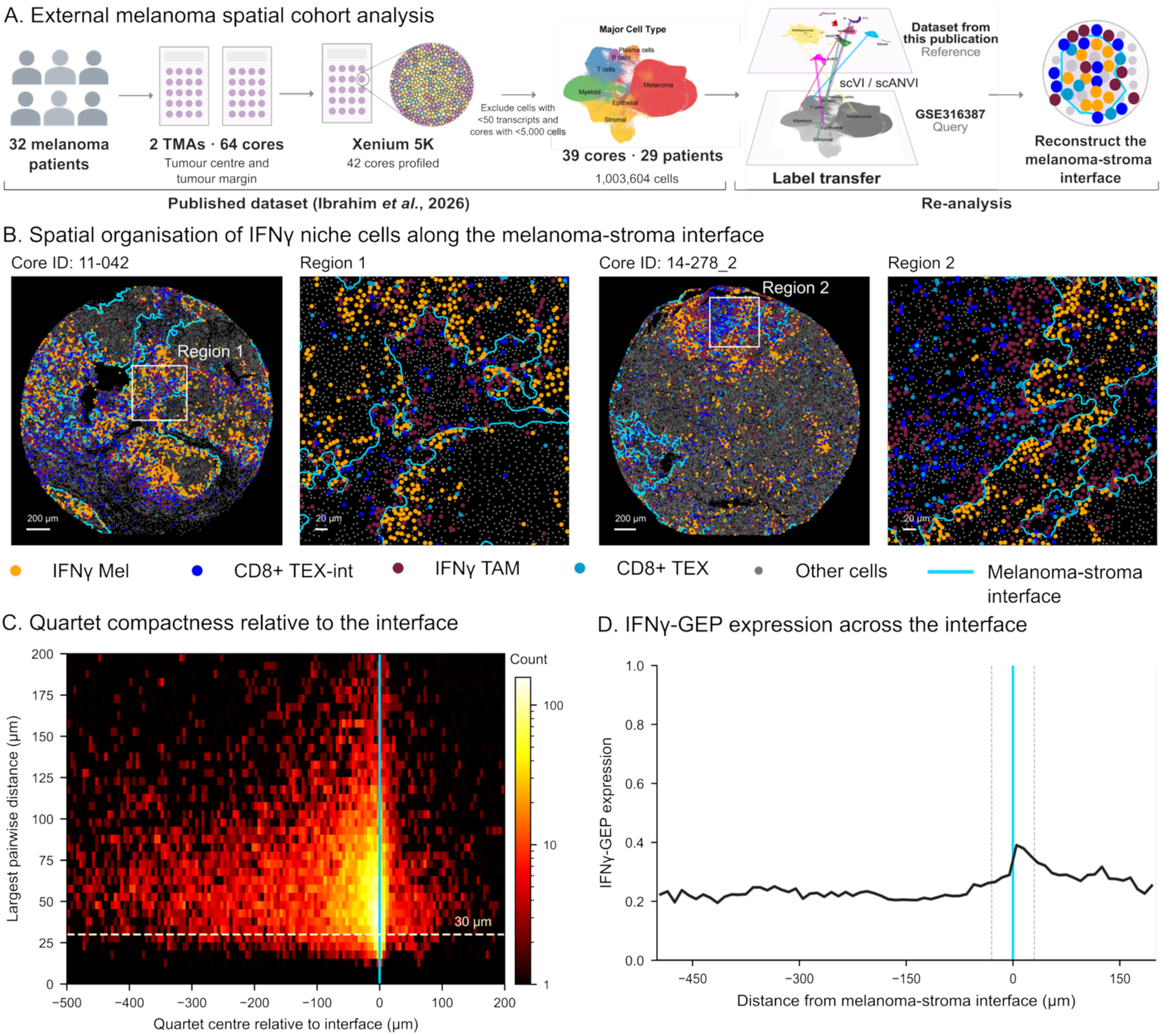
The cellular and spatial organisation of the IFNγ-GEP recurs in an independent melanoma cohort. **A.** External cohort and reanalysis workflow. **B.** Representative core spatial maps and enlarged regions showing the four IFNγ-niche states. Scale bars, 200 µm and 20 µm. **C.** Four-cell quartet counts stratified by quartet-centre distance from the interface and maximum pairwise separation. Colour indicates counts on a logarithmic scale. **D.** Spatial IFNγ-GEP expression across the interface, averaged across contributing cores per 10-µm bin using the nine measured signature genes.

Spatial maps showed the four populations positioned along the intratumoural melanoma-stroma interface (Fig. 4B). All four states had median core-level positions within the ±30-µm interface zone: −16.4 µm for IFNγ Mel, +2.6 µm for CD8+ TEX, +4.2 µm for IFNγ TAM, and +16.8 µm for CD8+ TEX-int (Supplementary Fig. 8B). We next examined four-cell configurations comprising an IFNγ Mel anchor and its nearest IFNγ TAM, CD8+ TEX-int and CD8+ TEX partners. Quartets with shorter pairwise distances between all four cell states accumulated near the interface, whereas those with larger distances extended into the melanoma compartment (Fig. 4C).

The aggregate IFNγ-GEP likewise peaked near the melanoma-stroma boundary (Fig. 4D). Expression within the interface zone (±30-µm) was higher than in symmetric flanking regions, that is, tumour core and stroma, after adjustment for disease status and accounting for repeated cores within patients (adjusted difference 0.071, 95% CI 0.030–0.112; P=0.0015; 38 cores, 28 patients). Analysis of another public whole melanoma tissue section showed a corresponding spatial arrangement [40] (Supplementary Fig. 9). Thus, the independent cohorts reproduced both the complementary cellular expression programmes and their interface-associated spatial organisation, identifying the melanoma-stroma boundary as a recurrent anatomical site of multicellular IFNγ-GEP expression.

### B-cell infiltration is associated with greater abundance and transcriptional activity of the four-cell IFNγ niche

Having mapped the IFNγ-GEP to the four-state IFNγ niche in two independent melanoma cohorts, we next examined whether the IFNγ-GEP differed by clinical characteristics in our discovery cohort. Neither was significantly associated with disease stage or sex (Supplementary Fig. 8C-D). Given the previously described association of B cells with immunotherapy response, we next assessed whether B cell frequency correlates with the IFNγ niche [13, 14]. Matched whole-tissue sections corresponding to the TMA cores were assessed for CD20 staining by a board-certified pathologist, stratifying the cohort into B-cell-poor, scattered or B-rich tumours (Fig. 5A). B-cell abundance within the corresponding TMA cores increased across these categories, matching the whole slide-level classification (β = 0.051 per category, P = 4.0 × 10⁻⁶; Fig. 5B; Supplementary Table 19). Together, this allowed us to ask how IFNγ niche heterogeneity relates to the broader tissue immune context, defined by whole-tissue B-cell infiltration.

**Figure 5:**
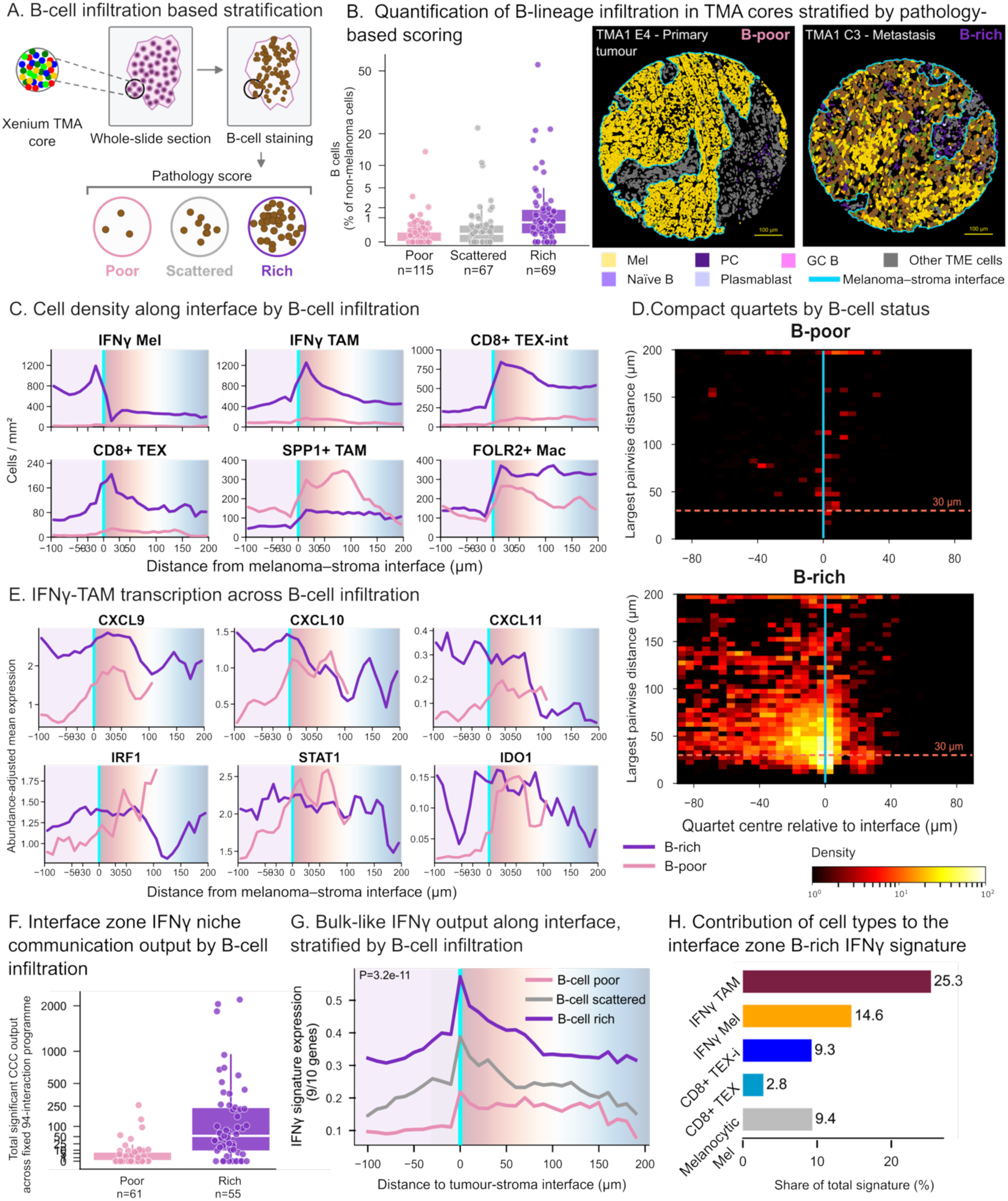
B-cell infiltration is associated with greater availability of the IFNγ niche. **A.** Pathologist-defined stratification of spatial cohort. **B.** Left, correspondence between pathology-based stratification and quantitative B-cell fractions (as percentage of non-melanoma cells) within TMA cores; n=251 cores, 133 patients. Right, spatial maps of representative B-cell-poor and B-rich cores. Scale bars, 100 µm. **C.** Spatial density of selected cell states relative to the melanoma-stroma interface in B-cell-poor and B-rich tumours. n=125 cores, 77 patients. **D.** Distribution of four-cell configurations by B-cell status. Heatmaps represent configuration counts stratified by distance from the interface and maximum pairwise separation. B-poor, 238 configurations from 31 cores, 25 patients; B-rich, 5,320 configurations from 49 cores, 28 patients. **E.** Expression profiles of IFNγ-response genes in IFNγ TAMs across the interface in B-cell-poor and B-rich tumours at matched local cell density; n=85 cores, 54 patients. **F.** Cumulative ligand-receptor communication output for the predefined IFNγ-niche interactions at the margin interface; n=116 cores, 72 patients. **G.** Bulk-like IFNγ-GEP expression across the melanoma-stroma interface, stratified by pathology-defined B-cell infiltration; n=169 cores, 106 patients. **H.** Cellular contributions as percentages of total interface IFNγ-GEP expression in B-rich tumours (59 cores, 34 patients).

B-rich tumours contained greater densities of IFNγ Mel, IFNγ TAM, CD8+ TEX-int and CD8+ TEX at the intratumoural melanoma-stroma interface, whereas SPP1+ TAMs were more abundant in B-poor tumours and FOLR2+ macrophage densities were comparable between groups. Therefore, B-cell infiltration was associated with selective enrichment of the IFNγ niche populations rather than a generalised increase in interface immune-cell density (Fig. 5C; Supplementary Fig. 8E-F; Supplementary Table 20). B-rich tumours also contained 23.3-fold more IFNγ-nice four-state quartets per unit interface area than B-poor tumours (RR = 23.27, P = 1.15 × 10⁻¹⁸), and 62.3-fold more compact quartets (RR = 62.26, P = 6.60 × 10⁻¹²; Fig. 5D; Supplementary Fig. 10A). This highlights that B cell frequency is strongly associated with the four-cell IFNγ niche.

Having established that B-rich tumours contain more of the four-cell IFNγ niche, we next asked whether this was associated with greater niche-associated transcriptional output (Supplementary Fig. 10B-G). In interface IFNγ TAMs, the prespecified six-gene IFNγ-response programme comprising CXCL9, CXCL10, CXCL11, IRF1, STAT1 and IDO1 was higher in B-rich tumours (β = 0.815, 95% CI 0.492-1.138, P = 7.70 × 10⁻⁷), however adjustment for IFNγ-TAM density attenuated the association with B-cell-status (β = 0.239, 95% CI −0.044-0.522, P = 0.098; Fig. 5E), indicating that the stronger IFNγ-response signal in B-rich tumours was at least partially linked to the greater abundance of IFNγ TAMs. Spatial ligand–receptor output from the predefined IFNγ-niche interaction set was likewise higher in B-rich tumours (β = 2.786, 95% CI 1.928-3.644, P = 1.96 × 10⁻¹⁰; Fig. 5F). Of the 94 IFNγ niche interactions defined independently of B-cell status, 76 were higher in B-rich tumours and none in B-poor tumours (Supplementary Table 21). Thus, the greater availability of the IFNγ niche in B-rich tumours was accompanied by increased transcriptional and ligand–receptor output.

### B-cell infiltration is associated with a stronger bulk IFNγ-GEP

We next asked whether these differences were reflected in the clinically-relevant bulk IFNγ score. Whole-core IFNγ scores increased from 0.112 in B-poor to 0.198 in scattered and 0.337 in B-rich tumours (q=5.76×10⁻¹¹), whereas scores did not differ significantly by disease stage or sex (q = 0.809 and q = 0.546, respectively; Supplementary Table 22). Spatially, the signature peaked at the intratumoural melanoma-stroma interface and increased across the same B-cell strata, with mean interface scores of 0.133, 0.234 and 0.410 in B-poor, scattered and B-rich tumours, respectively (β = 0.138 per category, 95% CI 0.097–0.179, P = 3.19 × 10⁻¹¹; Fig. 5G; Supplementary Fig. 11A; Supplementary Table 22). B-cell infiltration was therefore associated with a stronger interface-localised bulk IFNγ-GEP.

Within B-rich cores, the four IFNγ states together accounted for 52% of the IFNγ-GEP at the interface: IFNγ TAMs contributed the highest total interface signature (25.3%), followed by IFNγ Mel (14.6%), CD8+ TEX-int (9.3%) and CD8+ TEX (2.8%) (Fig. 5H; Supplementary Table 23). The stronger bulk IFNγ expression in B-rich cores therefore peaked at the melanoma-stroma interface and reflected the combined output of components of the spatial IFNγ niche rather than expansion of a single cellular source.

### B cell depletion in melanoma patients is accompanied by a lower IFNγ-GEP score

Given the correlation of the IFNγ niche with B cell frequency, we next tested how B-cell depletion affected these cell types. Melanoma tissue samples from patients treated with anti-CD20 at baseline and on-treatment were analysed using bulk RNA-seq [13] (Fig. 6A). The ten-gene IFNγ-GEP decreased in five out of six patients after B-cell depletion (Fig. 6B; Supplementary Table 24). To delineate cellular and gene-level sources of changes in IFNγ-GEP, we performed scRNA-seq on paired biopsies from 3 patients. After annotating major cell types, we mapped IFNγ Mel, IFNγ TAM and a combined CD8+ TEX-int/TEX population, as the two exhausted T-cell states were not resolved separately (Supplementary Fig. 12A–B; Supplementary Table 25). Fractions of Antigen Presentation-like melanoma or IFNγ Mel state decreased from 0.68% to 0.53% in P6, 1.36% to 0.59% in P2 and 6.22% to 2.93% in P4 (Fig. 6C, left). CD8+ TEX-int/CD8+ TEX likewise decreased from 3.55% to 2.63%, 18.85% to 6.9% and 13.28% to 9.64%, respectively (Fig. 6C, left). IFNγ TAM abundance decreased in P6 and P2 but increased slightly in P4 ((Fig. 6C, left; Supplementary Table 26). Lower IFNγ-GEP in post treatment biopsies did not reflect uniform suppression of every constituent gene: P2 and P4 showed broad decreases, whereas P6 showed a mixed response (Fig. 6C, right; Supplementary Fig. 12D; Supplementary Table 27). This highlights that B-cell depletion is associated with a decrease in the key cell types responsible for the bulk IFNγ-GEP.

**Figure 6:**
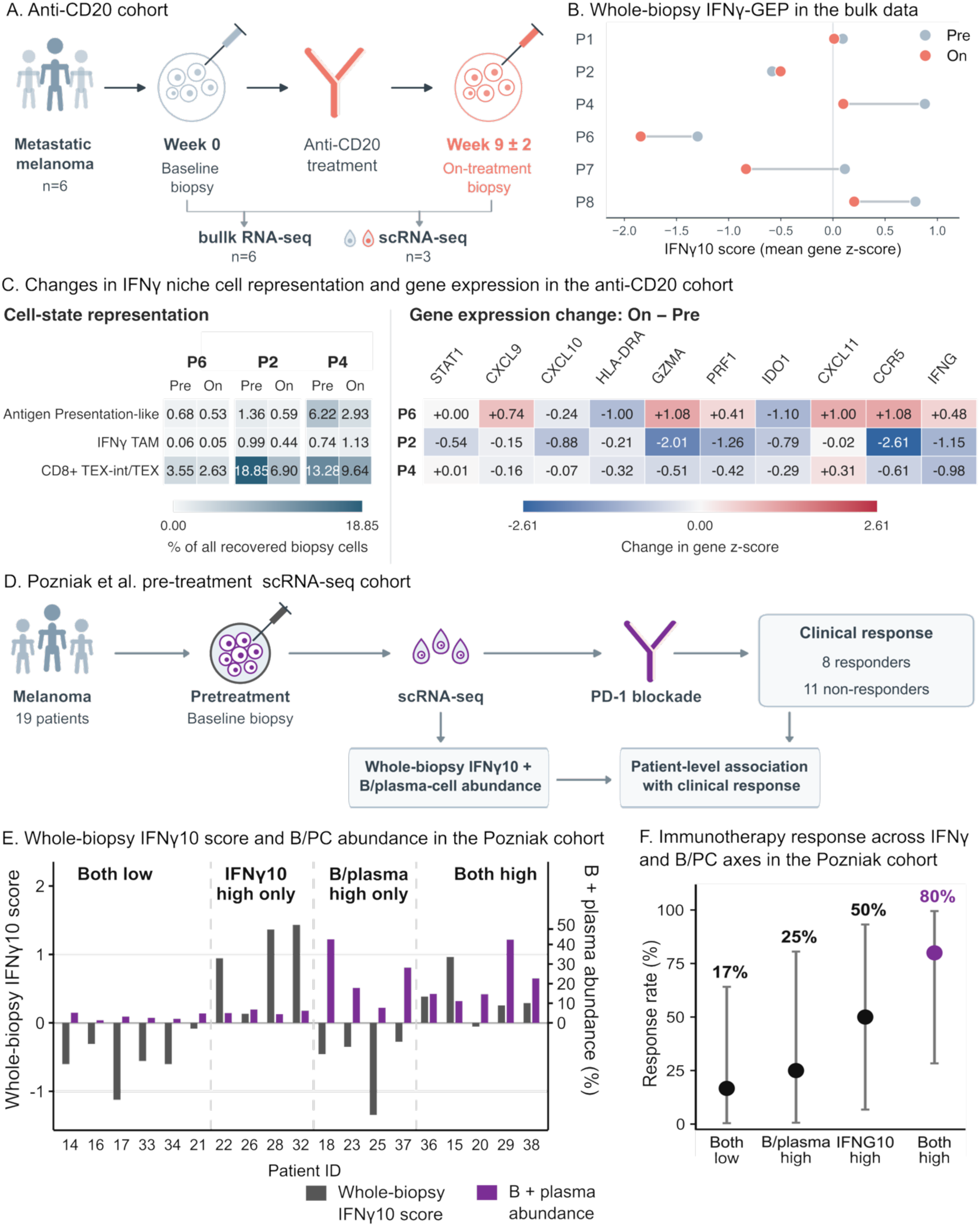
The bulk IFNγ-GEP reflects multicellular niche output and decreases following B-cell depletion. **A.** Study design for B-cell depletion clinical trial. **B.** Ten-gene IFNγ-GEP scores in the bulk RNA-seq data from six patients. Lines connect paired biopsies pre and on anti-CD20 treatment; n=6. **C.** Left, abundance of mapped IFNγ Mel, IFNγ TAM and combined CD8+ TEX-int/TEX populations as percentages of all recovered cells before and on treatment. Right, on-treatment minus pretreatment gene z-scores. n=3 patients. **D.** Independent pretreatment melanoma scRNA-seq cohort from Pozniak et al. [7]. **E.** Patient-level whole-biopsy IFNγ scores (grey, left axis) and B-cell/plasma-cell abundance (purple, right axis). Values strictly above each cohort median were classified as high and values at or below it as low. **F.** Response proportions within the four joint axes.

### B-cell abundance and IFNγ-GEP better predict response to PD-1 blockade than either alone

We next asked whether the relationship between B-cell abundance and IFNγ score extended to immunotherapy response. We examined an external immunotherapy cohort with pretreatment scRNA-seq data from 19 patients, comprising 8 responders and 11 non-responders (Fig. 6D; Supplementary Table 28) [7]. We quantified whole-biopsy IFNγ scores together with B-cell/plasma-cell abundance in each pretreatment sample (Supplementary Fig. 13A-C). Stratification by the cohort median of each axis resolved four groups representing their individual and combined elevation (Fig. 6E). Response rates were 16.7% when both axes were low (1/6 patients), 25.0% when B-cell/plasma-cell abundance alone was high (1/4), 50.0% when the IFNγ score alone was high (2/4), and 80.0% when both were high (4/5; Fig. 6F). The highest response rate therefore occurred in tumours combining elevated IFNγ-signature expression with a B-cell/plasma-cell-rich microenvironment.

## Discussion

Our data shows that the clinically validated ten-gene IFNγ-GEP [5] is not the property of a single cell type, but the readout of a spatially organised IFNγ niche. This niche, comprising IFNγ Mel, IFNγ TAM, CD8+ TEX-int and CD8+ TEX, is localised at the intratumoural melanoma-stroma interface and is linked to B cell infiltration. Thereby, our findings give the IFNγ-GEP a cellular and spatial basis, and link two complementary immune axes.

The tumour-stroma boundary is a known site of immune engagement. Previous studies have shown spatially restricted tumour-immune interactions at the boundary [41], antigen-presentation-rich regions supporting CD8+ T-cell engagement [42], and proximity of macrophages to tumour edges and cytotoxic T-cells being linked to therapy response [43]. Our data mapped these independent observations onto a single IFNγ niche. We additionally identified IFNγ-responsive melanoma cells positioned alongside macrophages and CD8+ T cells within this niche, thereby identifying tumour cells as active participants in the niche and not only its target.

Exhaustion and inhibitory regulation are known to coexist with effector function in antitumour immunity: partially exhausted CD8+ T cells retain IFNγ production and associate with checkpoint blockade response [44], and macrophages can support antitumour immunity [12, 45], or, following reprogramming by melanoma cells, promote dysfunction [46]. IFNγ itself can induce inhibitory programmes including IDO1 and PD-L1 [47]. Our data places these activating and inhibitory programmes within the same cells in the IFNγ niche: CD8+ T cells express IFNG and cytotoxic effector genes despite exhaustion-associated programmes, while IFNγ TAMs combine T-cell-recruiting CXCL9/10/11 with immunoregulatory IDO1 and CD274. A high IFNγ-GEP may therefore reflect an organised immune response in which recruitment and effector activity coexist with potentially reactive inhibitory feedback within the same cell types.

The association of IFNγ niche with intratumoural B cells in our data was unexpected. B cells in melanoma are typically described as peritumoural [48, 49] and studied within TLS [14, 15], yet those linked to the IFNγ niche were mostly dispersed single cells within tumour tissue, co-localising instead with CD8+ T cells, CD4+ TCM and FRC CAFs. This matches previous observations where quantitative assessment of the stromal B-cell abundance, including locally scattered B cells, predicted response to immunotherapy better than B-cell aggregates or TLS [50]. Therefore, our data indicates that the role of B cells extends beyond TLS to a wider lymphoid-stromal immune organisation in melanoma.

Our clinical data, where B-cell depletion in melanoma patients led to a reduction of the IFNγ-GEP and associated IFNγ niche cells, further reinforces that this association may represent a B-cell dependent mechanism. This extends our earlier bulk evidence of reduced melanoma inflammation following B-cell depletion [13]. However, it does not resolve direction at baseline: intratumoural B cells may be required to induce the IFNγ niche, or a B-cell dependent inflammatory environment may favour this niche’s accumulation. Distinguishing these phenomena requires functional studies using *in vivo* melanoma models.

Nevertheless, our findings decompose a validated bulk biomarker into its cellular sources. Macrophage chemokine production, malignant-cell interferon responses, and T-cell effector programmes contribute to one aggregate readout from a shared, definable location - the intratumoural melanoma–stroma interface - and abundance of cells tracks with intratumoural B-cell infiltration outside of TLS. Therefore, the IFNγ-GEP reflects both the local multicellular niche producing it and the wider immune organisation sustaining it. Additionally, these data provide a rational framework for refining the IFNγ-GEP’s predictive performance, for instance through cellularly deconvoluted or spatially resolved scoring, and for designing improved immunotherapeutic strategies that modulate its underlying cellular sources.

## Methods

### Spatial cohort and spatial transcriptomic profiling

Tissue microarrays (TMAs) comprising 272 cores from 141 patients were generated from formalin-fixed paraffin-embedded blocks from melanoma patients across primary tumours and metastases. Tumours were obtained with informed patient consent, and the pathology files were retrieved as approved by the local Ethics Committee of the Cantonal Hospital Baselland, Liestal, Switzerland (EKNZ vote BASEC 2016-01499) and the Medical University of Vienna (ethics vote 1999/2019). Tumour tissue analysis and read-out strategy were also approved by the Ethics Committee of the Medical University of Vienna (ethics vote 1999/2019). Histological diagnoses were reviewed by two authors, a board-certified pathologist (K.D.M.) and a board-certified dermatologist (S.N.W.).

To control the suitability of FFPE blocks from human melanoma (e.g., autofluorescence, signal-to-noise ratio, presence and absence of intratumoural B cells), sections were stained with hematoxylin and eosin (H&E) as well as multiplex immunofluorescence for the presence of B cells and TLS as previously described [51, 52]. These stains were used to identify tumour regions within FFPE donor blocks, representing intratumoural areas with or without B cells, while excluding stromal septa and TLS. Cores of 0.6 mm diameter were taken from these areas on a TMA Grand Master Tissue Microarrayer (3DHistech) to assemble recipient TMA blocks.

TMAs were processed for the 10x Genomics Xenium 5K platform with a pre-defined 5,001-gene panel (Xenium Prime 5K Human Pan Tissue & Pathways Panel) and 50 custom genes using manufacturer’s instructions. Raw Xenium output was processed using the 10x Genomics Xenium Ranger pipeline (version xenium-4.0.1.0), and cell segmentation was performed using Multi-Tissue Stain segmentation, incorporating nuclear, boundary and interior-RNA stains, with 5-µm nuclear expansion where required. Transcripts were retained at QV≥20. Core outlines were defined in Xenium Explorer, and cell centroids were assigned by point-in-polygon membership. All spatial calculations were performed within individual cores.

### Cell annotation and transcriptional programmes

RCTD used the integrated scRNA-seq reference of immune-checkpoint-blockade-treated cancers [18, 19], collapsed to broad cell types, in doublet mode with UMI limits of 20– 2,000. SPLIT corrected transcript spillover using a 20-nearest-neighbour graph pruned at 15 µm; cells with secondary-lineage neighbourhood support ≥0.05 underwent purification [20]. Unprocessed genes absent from the reference were restored from the original counts. Corrected expression was normalised to 10,000 counts per cell and log1p-transformed. Broad annotation used 3,000 highly variable genes, non-spatial PCA, a 50-neighbour graph and Leiden clustering at resolution 0.8. Eleven broad classes were annotated using canonical markers, reference support and spatial localisation.

Lineage-specific cNMF was used to [21] evaluate ranks 2–12 using 100 iterations per rank and consensus density threshold 0.5. Rank selection considered reconstruction, stability, redundancy and repeated fits to 80% cell subsamples. Components were interpreted using their gene loadings and canonical markers; dominant usage and curated annotation defined cell states. Mixed/artefactual annotations were excluded, leaving 506,935 cells and 5,051 measured genes. Endothelial subtypes were combined for the cohort census but retained separately in the spatial co-localisation analysis. State representation in a core required ≥5 cells. Melanoma-state fractions used all melanoma cells as the denominator. Dominant-context analyses required ≥50 melanoma cells per core; a state comprising ≥40% was designated dominant, and other eligible cores were classified as Mixed.

Marker contrasts used raw-count pseudobulks for each patient’s focal state and remaining melanoma or non-melanoma cells, respectively. Counts were transformed as log2(CPM+1). Patients required ≥20 cells in both groups. Gene-wise within-patient differences were tested by one-sample t-tests, with BH correction across genes within each state contrast and ≥10 eligible patients for inference.

### External validation of melanoma programmes in the Pozniak cohort

The six melanoma programmes were evaluated in malignant cells from the Pozniak melanoma atlas [7] using top 50 genes in the accepted cNMF loadings. Expression was normalised to 10,000 counts per cell and log1p-transformed; programme scores used expression-matched control genes. One-versus-rest AUROCs were calculated within patients with ≥20 target and ≥20 comparator cells and summarised across ≥3 patients.

Sensitivities used the leading 25 and 100 genes. IFNγ-programme specificity was additionally assessed by directly comparing Antigen Presentation and type-I interferon-response malignant cells.

To assess IFNγ-Mel identity independently of proximity to IFNγ TAMs, nearest-centroid distances were calculated within cores. Melanoma marker detection was re-evaluated after excluding cells within 5, 10, 15, 20, 30, 40 or 50 µm of an IFNγ TAM; cores without IFNγ TAMs were retained as a separate descriptive group. Analyses required ≥5 relevant cells per core and ≥5 patients. For the fixed 20-µm exclusion, paired core-level detection fractions were arcsine-square-root-transformed and analysed using an intercept model with patient-clustered errors; median percentage-point changes had 95% intervals from 2,000 patient-cluster bootstrap replicates. BH correction covered the 11 prespecified markers: MLANA, MITF, SOX10, TFAP2A, STAT1, IRF1, GBP1, CXCL9, CXCL10, CD274 and IDO1.

Continuous models related arcsine-square-root-transformed programme usage to log1p distance from the nearest IFNγ TAM, adjusting for log1p transcript depth and signed interface distance, with core fixed effects and patient-clustered errors. BH correction covered the six retained melanoma programmes. The IFNγ programme was also modelled within IFNγ Mel alone. For the matched-proximity comparison, IFNγ Mel and Melanocytic Mel each required ≥5 cells within 20 µm of an IFNγ TAM in the same core. Core-level marker detection fractions were averaged within patients and compared by paired Wilcoxon tests, with BH correction across the same 11 markers and 2,000 patient bootstrap replicates.

### Short-range co-localisation and spatial communities

Cross-type Ripley K functions were calculated from cell centroids within cores containing ≥100 cells, with ≥10 cells of each tested state [22]. Cross-K was calculated with translation edge correction and transformed to Cross-L excess,

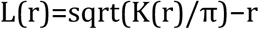

Values were averaged over 8.84–20 µm. A state pair entered the recurrent graph when evaluable in ≥10 cores from ≥5 patients, with a positive median ordinary Cross-L value and positive values in ≥60% of evaluable cores. Inclusion therefore reflected recurrent positive co-localisation. One hundred within-core label permutations provided diagnostic null distributions rather than the graph-inclusion criterion.

Retained edges were weighted by positive ordinary Cross-L strength multiplied by recurrence, plus half the positive inhomogeneous Cross-L strength, then adjusted for the geometric mean of the states’ core prevalences. Consensus Leiden clustering used the RB configuration model at resolution 1.2, 1,000 perturbed runs, consensus threshold 0.8. Robustness analyses varied recurrence thresholds (40–80%), distance bands, density correction and Leiden resolution (0.6–2.0). Edge overlap and adjusted Rand indices assessed topology and community agreement. Patient-cluster bootstrap and one-core-per-patient resampling each used 250 replicates; additional comparisons omitted individual TMAs. Direct 20-µm neighbour enrichment compared observed state-pair edges with expectations from core-level state abundances, using a 0.5 pseudocount in log2 observed/expected ratios. Inhomogeneous Cross-K with 20- and 30-µm smoothing bandwidths provided an additional check.

### Reconstruction of the melanoma-stroma interface and cell-state positioning

Melanoma patches were reconstructed from segmented cell polygons by buffering 8 µm, uniting connected polygons, retaining components containing ≥10 melanoma cells, and debuffering. Remaining micro-patches were recovered by DBSCAN (ε=20 µm, min_samples=1), retaining clusters with ≥3 cells. Cores required ≥50 non-melanoma cells and ≤90% melanoma cells. Signed distances were negative inside melanoma patches and positive in stroma. Boundary segments within 10 µm of the core rim were censored; cores without an eligible boundary were excluded from interface analyses.

The retained interface cohort comprised 169 cores from 106 patients. Reconstruction sensitivities varied minimum patch size and rim censoring.

The interface zone was −30 to +30 µm; intratumoural zone was <−30 µm and stroma >+30 µm unless a bounded window is specified below. Positioning used core/state medians with ≥5 cells. Melanoma-state mixed models adjusted for disease and dominant melanoma context, excluding Mixed and melanoma-sparse contexts, with a patient random intercept. The overall state effect used a maximum-likelihood likelihood-ratio test; BH correction covered five contrasts against Melanocytic Mel. TME states required ≥10 cores and ≥5 patients and were modelled separately with disease adjustment and patient random intercepts. Disease-centred intercepts tested position against zero. BH correction covered the 15 states displayed in Fig. 3C and, separately, the complete 23-state set in Supplementary Table 12.

Spatial-community fractions used all non-melanoma cells in each core and 10-µm distance bin as the denominator, retaining zero fractions for absent communities and weighting cores equally. SC3 enrichment compared each core’s interface fraction with its pooled flanks (−90 to <−30 µm and >30 to +90 µm), using a disease-adjusted mixed model with patient random intercept.

### Spatial gene expression analyses

Descriptive expression profiles used log1p-normalised expression. Formal interface-enrichment tests considered three programmes: IFNγ TAM (CXCL9, CXCL10, CXCL11, IRF1, STAT1, IDO1), SPP1+ TAM (SPP1, LDHA) and mCAF (FN1, POSTN). Each core required ≥5 relevant cells in both the interface and pooled ±30–90-µm flanks. Genes were standardised across eligible core/window means and averaged with equal weights. Interface-minus-flank scores were tested in disease-adjusted mixed models with patient random intercepts, with BH correction across three programmes.

CD8+ T programmes comprised progenitor (IL7R, SELL, TCF7), effector (IFNG, GZMB, GZMA, CCR5, PRF1, CXCR3) and exhaustion (HAVCR2, PDCD1, LAG3) genes. Descriptive CD8 heatmaps used cell-weighted 20-µm bins from −100 to +200 µm, requiring ≥10 cores and ≥30 cells per bin. Formal programme comparisons used intratumoural (−90 to <−30 µm), interface and stromal (>30 to +90 µm) windows, with ≥5 cells in at least two windows per core, ≥10 informative cores and ≥8 patients. Genes were standardised using cell-count-weighted core/window means and variances. Weighted least squares included core fixed effects and patient-clustered covariance. Omnibus and pairwise compartment tests had separate BH families across 11 programmes: three CD8 programmes in each of three CD8 states, the IFNγ-TAM programme and the IFNγ-Mel programme (STAT1, IRF1, CD274, IDO1).

### Four-cell IFNγ-niche configurations

Each IFNγ Mel anchor was paired with its nearest IFNγ TAM, CD8+ TEX-int and CD8+ TEX within the same core; all three partner states had to be present. Heatmaps located quartets by the signed boundary distance of their geometric centre, calculated from the mean of the four centroid coordinates. Compartment comparisons used the anchor’s signed distance: interface −30 to +30 µm versus intratumoural −90 to <−30 µm.

Compact quartets required all six pairwise centroid distances ≤30 µm. Minimum-spanning-tree length was the shortest total centroid-edge length connecting all four cells. Near-contact connectivity required a connected graph of segmented polygons with gaps ≤1 µm; this was evaluated among all configurations and separately among compact quartets, with ≤2 µm as a sensitivity. The geometry null independently permuted the three partner displacement vectors within core, compartment and 20-µm anchor-distance strata, using 1,000 permutations. Core-level observed-versus-null summaries were averaged within patients and tested in the prespecified direction by one-sided Wilcoxon signed-rank tests, requiring ≥10 patients. BH correction was applied within the corresponding geometry and contact families.

### Spatial ligand-receptor analysis

stLearn used human connectomeDB2020_lit interactions, refined cell-state labels and a 30-µm neighbour graph, separately within each core’s interface and intratumoural compartments [53]. Analyses used 1,000 random ligand–receptor pairs, 200 label permutations, minimum support of three cells and P<0.05 for supported calls, with deterministic core-specific seeds. Supported communication counts represent transcript-based spatial support. Rates divided supported counts by all 30-µm graph edges in the same core/compartment and multiplied by 1,000.

The IFNγ-niche retained interactions with ≥10 testable patients and ≥20% interface-patient recurrence after review of ligand–receptor identity, cellular expression and direction. Its 94 exact directed interactions formed 35 biological families and 63 dyad-specific family groups; 20 interactions spanning all six state pairings were displayed. For interface-versus-intratumoural inference, outputs were aggregated within patients using summed counts and ratio-of-sums rates. Directed state-pair/programme comparisons required ≥5 paired evaluable patients and ≥5 paired patients with positive support. Paired Wilcoxon tests used BH correction across 31 evaluable comparisons.

### External spatial validation

Processed Xenium data from GSE316387 [39] comprised 1,003,604 cells from 39 cores and 29 patients. Curated discovery-atlas labels were transferred using shared measured genes and raw counts. Reference sampling was capped at 3,000 cells per fine state. scVI used two layers and 30 latent dimensions, followed by scANVI reference training and query adaptation (100, 30 and 30 epochs, respectively). Broad labels required summed lineage probability ≥0.70; fine labels additionally required conditional probability ≥0.60 and a ≥0.15 gap between the two highest conditional probabilities. Other cells remained unassigned at the relevant level.

Accepted broad melanoma calls defined the boundary, including cells with uncertain fine states. Interface reconstruction, rim censoring and quartet definitions followed the discovery analysis; 38 cores from 28 patients supported interface analyses. State-position models used core medians, disease adjustment and patient-clustered errors, with separate BH families for four states and six pairwise differences. Quartet heatmaps used geometric-centre distance and maximum pairwise separation. The nine-gene IFNγ index was calculated from log1p counts-per-10,000 expression. Profiles averaged nonempty core/bin means in 10-µm bins with equal core weighting. The reported interface contrast compared −30 to +30 µm with pooled surrounding tissue from −500 to <−30 µm and >30 to +200 µm, requiring ≥5 cells in each compared region. Within-core differences were analysed by disease-adjusted OLS with patient-clustered errors and t-based intervals. The expanded-window testing family comprised pooled surrounding tissue, intratumoural and stromal comparisons, retaining a slot for the non-evaluable comparison during BH correction.

A separate public 10x Genomics Xenium Prime human-skin primary-dermal-melanoma section provided descriptive whole-section validation [40]. Melanoma proxies required detection of ≥2 of MLANA, SOX10, MITF and DCT; T-cell and myeloid proxies used CD3E/CD4/CD8A/CD8B and CD68, respectively, after melanoma assignment. Its boundary used a 2-µm polygon buffer and ≥10-cell patches. The measured IFNγ genes were scored from log1p counts per 10,000 transcripts and profiled against signed boundary distance.

### Pathology-defined B-cell infiltration

Matched CD20-stained sections were classified by pathology as B-cell-poor, scattered or B-cell-rich. Concordance was checked using conventional B cells (Naïve B plus GC B) divided by all non-melanoma cells; the arcsine-square-root fraction was regressed on ordinal B status and disease, with patient-clustered errors.

Whole-core B-rich-versus-B-poor comparisons tested 25 non-B states using arcsine-square-root fractions, disease adjustment, standardised log1p denominator size and patient-clustered errors. Melanoma fractions used all melanoma cells; TME fractions excluded keratinocytes, pericytes, smooth-muscle, neural, mast and endothelial cells from their denominator. BH correction covered the 25 tests. The separate six-state melanoma-composition analysis used disease-adjusted mixed models with patient random intercepts and BH correction across six states.

Physical density was the state count divided by eligible tissue area. For the 12 states selected by whole-core composition, log1p density was tested separately in interface and intratumoural tissue, and as a within-core difference, using disease-adjusted OLS with patient-clustered errors and separate 12-test BH families. Descriptive 10-µm density curves pooled cell counts and valid areas within B-status groups; selected curves additionally included IFNγ TAMs. Available, compact and near-contact quartet counts were analysed using disease-adjusted Poisson models with log valid-interface area offsets and patient-clustered errors; BH correction covered these three burden endpoints.

Interface transcription required ≥5 cells of the relevant state per core. Eleven programmes were tested: the IFNγ-TAM and IFNγ-Mel programmes above and progenitor, effector and exhaustion programmes in each of three CD8 states. For these B-status analyses, the effector programme comprised IFNG, GZMA, PRF1, CCR5 and CXCR3. Core-level gene means were standardised and averaged within programmes. Primary disease-adjusted OLS models used patient-clustered errors; density-conditioned models additionally included log1p same-state interface density. Separate BH families covered 11 primary and 11 conditioned tests. Gene-level corrections covered six TAM genes, four melanoma genes and 11 genes within each CD8 state.

Density-conditioned profiles modelled core/bin expression against B status, distance bin, their interaction, disease and log1p local same-state density, and were evaluated at a shared median density.

B-status ligand–receptor comparisons used the fixed interactions list independently of B status. Total output was summed across its 94 interactions per core and analysed as log1p output with disease adjustment and patient-clustered errors. The same model tested exact interactions; family models averaged member-interaction outputs before log1p transformation. BH correction covered 94 exact interactions and, separately, 63 families. These core-level models were distinct from the patient-aggregated compartment comparisons.

### Spatial IFNγ signature and cellular contributions

The clinical IFNγ10 signature comprised STAT1, CXCL9, CXCL10, HLA-DRA, GZMA, PRF1, IDO1, CXCL11, CCR5 and IFNG. HLA-DRA was not measured in the discovery Xenium panel, so spatial scoring used the remaining nine genes without substitution. Each cell’s index was their mean log1p-normalised expression. Core/bin scores were mean cell indices. A state’s absolute contribution was its summed cell indices divided by all cells in the same core/bin, ensuring that contributions reconstructed the total score. Group summaries weighted eligible cores equally and retained zeros for absent states. Relative contributions divided group-level mean absolute contributions by the corresponding total and summed to 100%.

Whole-core score associations with disease, sex and B status used OLS omnibus Wald tests with patient-clustered errors and BH correction across three tests. The ordinal B-status association with interface score used a separate disease-adjusted OLS model with patient-clustered errors.

### Anti-CD20 bulk RNA-sequencing analysis

Published whole-tissue RNA-sequencing counts were obtained from ArrayExpress E-MTAB-7473 [13]. Paired analyses included 12 biopsies from six patients: four treated with ofatumumab and two with rituximab. DESeq2 median-of-ratios normalisation used all 13 biopsies from seven patients, including one on-treatment-only biopsy excluded from paired comparisons. Signature-gene counts were transformed as log2(normalised count +1), and standardised using the six pretreatment biopsies’ gene-wise means and sample SDs, and averaged. The same reference parameters were applied to on-treatment samples; changes were calculated within patients.

### Anti-CD20 scRNA-seq analysis

Samples were collected with informed consent in the ofatumumab trial NCT01376713 under Medical University of Vienna approval 969-2010; separate data-release approvals were 1555–2016, 1413-2019 and 1999-2019. The trial enrolled ten patients with metastatic melanoma, as described previously [15]. Biopsies were obtained before treatment (week 0) and/or at week 9±2, following peripheral CD19+ B-cell depletion. Tumours were mechanically and enzymatically dissociated using the Miltenyi tumour dissociation kit and gentleMACS Octo Dissociator, cryopreserved and stored in liquid nitrogen.

Viable 7-AAD-negative cells were sorted using a FACSAria III (BD) with CD45, CD3, CD19, CD14, CD15, CD38, CD31, CD90 and FAP markers to enrich immune and stromal populations alongside the remaining melanoma-containing fraction. Approximately 2,000 cells were collected per available phenotype; absent populations were compensated by increased collection from the remaining populations. Approximately 20,000 cells per biopsy were split between two Chromium Next GEM 5′ V(D)J v1.1 preparations of approximately 10,000 cells each. Gene-expression libraries underwent 20 cDNA amplification cycles, Qubit/TapeStation quality control and NovaSeq paired-end 50-base sequencing at the Vienna BioCenter Core Facilities; replicate gene-expression data were pooled.

FASTQs were processed using CellRanger and analysed in Seurat. Cells with <1,000 detected genes or >10% mitochondrial expression were removed. Initial processing used SCTransform with patient regression, Harmony correction, 32 Harmony dimensions and clustering resolution 1.5. Subsequent lineage annotation used RNA LogNormalize (10,000), 3,000 variable genes and patient-adjusted Harmony embeddings. T cells used 20 dimensions and resolution 0.4. Myeloid/DC analysis used ten dimensions and resolution 0.6, followed by macrophage selection, reclustering with 20 dimensions and resolution 0.4, and canonical-marker annotation.

Antigen Presentation-like melanoma cells were mapped using a Pozniak-trained, L2-regularised logistic classifier with rank-transformed shared signature features, patient/class balancing and nested patient-held-out validation (seed 42). Assignment thresholds were derived from out-of-fold positive and negative reference scores; intermediate assignments remained unresolved. TEX-int and TEX were not resolved separately; the combined display category comprised TEX-int-annotated cells.

Paired analyses included six biopsies from three patients. Melanoma, macrophage and T/NK/ILC populations were each divided into their mapped niche state and remaining lineage cells, designated Other melanoma, Other macrophages and Other T/NK/ILC. Cells outside these lineages were assigned to B-cell, plasma-cell, other-myeloid, stromal/endothelial or unresolved categories for composition and gene contributions. State fractions used either all recovered cells or the complete corresponding lineage (niche plus Other) as denominator. Marker plots used log1p counts per 10,000, equal-patient summaries and gene-wise standardisation across the six niche/Other groups.

Whole-biopsy pseudobulks used all recovered cells. DESeq2 size factors were estimated across ten biopsies from seven patients. IFNγ10 scoring used log2(normalised count+1), gene-wise standardisation against five pretreatment biopsies using sample SDs, and equal gene averaging. Gene-source contributions used the same whole-biopsy size factor; paired changes were divided by each gene’s whole-biopsy pretreatment normalised expression. Source groups reconstructed whole-biopsy gene totals. Paired changes were descriptive.

### IFNγ score, B/plasma-cell abundance, and immunotherapy response in Pozniak cohort

Pretreatment scRNA-seq data from 19 patients in the Pozniak cohort [7] were aggregated across all cells into patient-level whole-biopsy pseudobulks and normalised using DESeq2. IFNγ10 scores averaged gene-wise z-scores of log2(normalised count+1), using means and sample SDs across the 19 pretreatment patients. Published response labels defined responders and non-responders; complete/partial responses mapped to response and stable/progressive disease to non-response were recorded in those categories.

B/plasma-cell abundance was their combined count divided by all non-melanoma cells. Values strictly above each cohort median were high; ties remained low. Response proportions in the four joint strata had exact Clopper–Pearson 95% intervals.

Sensitivity varied both cutoffs independently across the 40th–60th percentiles in five-percentile steps, keeping scores and response labels fixed.

### Statistical analysis

Clinical inference accounted for patients by aggregation, random intercepts or clustered errors as specified above. Tests were two-sided except prespecified directional quartet tests. BH correction was applied within the stated hypothesis families; P values and adjusted q values were distinguished, with q<0.05 defining FDR-supported findings.

Non-evaluable observations remained missing rather than being treated as biological absence, except those that defined composition, and contribution measurements retained zero when the relevant population was absent.

## Data availability

The unprocessed Xenium spatial transcriptomics data are available at Zenodo (10.5281/zenodo.23921808). The B cell depletion scRNA-seq data are available at GEO (GSE300360).

## Author contributions

Designed research: N.S., J.G.. Sample acquisition: K.D.M., S.N.W., J.G.. Sample analysis: C.W., B.S., M.S.. Data analysis: N.S., R.S.. Histopathologic assessment: S.N.W., P.T.. Acquisition of funding: J.G., N.S.. Writing of manuscript: N.S., J.G., S.N.W.. All authors reviewed and approved the final version of the manuscript.

## Acknowledgements

This work was funded by research grants from the Austrian Science Fund to J.G. (Grant number P35937) and to S.N.W. (P31127-B28 and IPPTO project number DOC 59-B33). N.S. was supported by a DOC fellowship from the Austrian Academy of Sciences (Grant number 27249). The Vienna Scientific Cluster (Project No. 71839) is gratefully acknowledged for providing computational resources.

## Declaration of use of generative AI

Generative AI tools (Mistral, Claude, and ChatGPT) were used to improve language, readability, and code. The authors reviewed and edited the output and take full responsibility for the final contents of this publication.

