## Supplementary Figures for "The melanoma IFNγ gene expression profile maps to a four-cell niche maintained by B cells at the intratumoural melanoma-stroma interface"

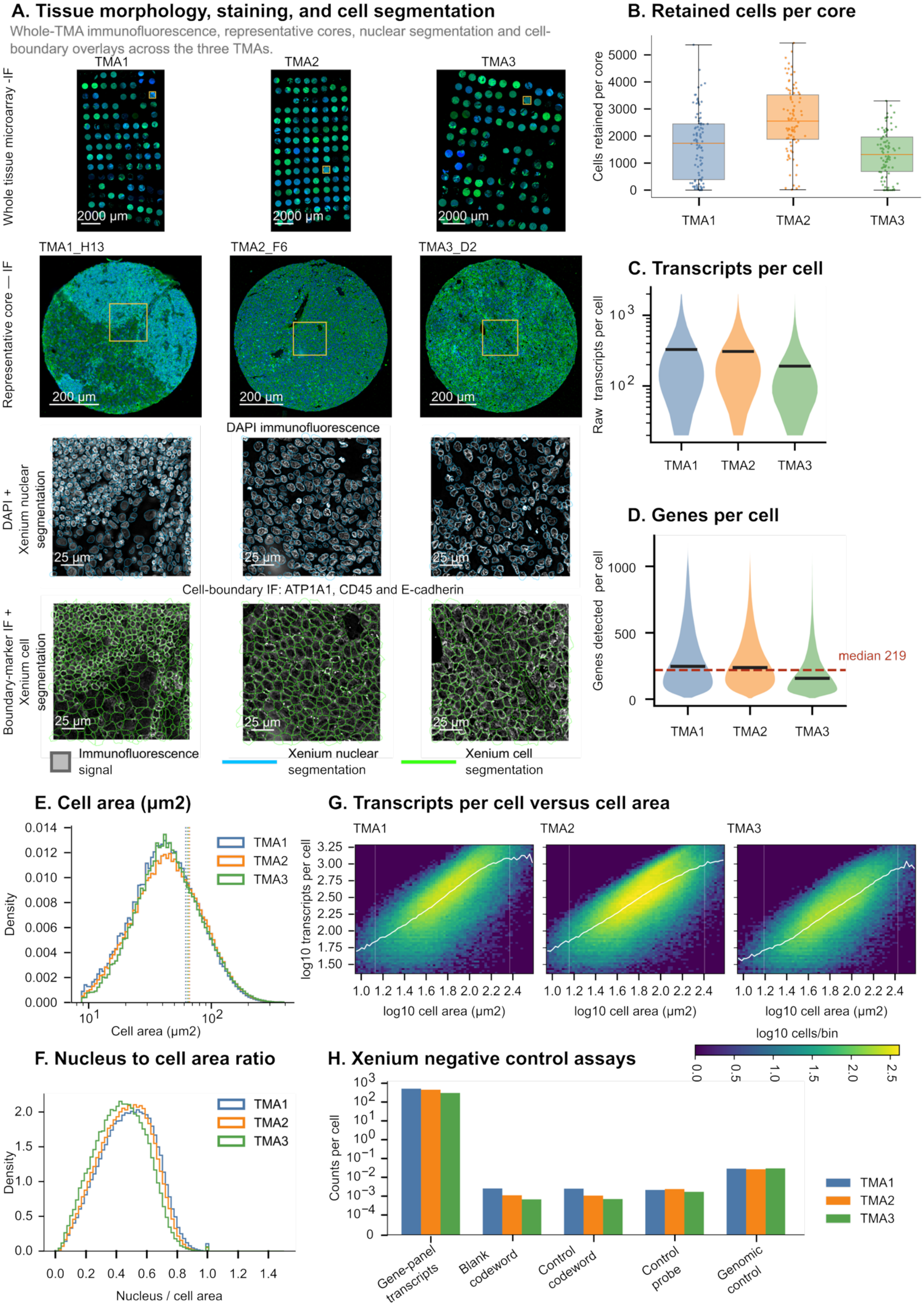


**Supplementary Figure 1. Tissue morphology, segmentation, and quality control. A.** Whole-tissue immunofluorescence (IF) overview of TMA1–TMA3 and representative core-level views. Top, low-magnification IF; middle, DAPI nuclear staining overlaid with Xenium nuclear segmentation; bottom, cell-boundary IF (ATP1A1, CD45 and E-cadherin) overlaid with Xenium cell segmentation. Scale bars, 2000 µm (whole TMA), 200 µm (core overview), 25 µm (segmentation close-ups). **B.** Post-QC cell counts across the cohort; the 506,935 final cells are represented as per-core counts. **C.** Raw per-cell transcript counts stratified by TMA. **D.** Per-cell gene detection; dashed line indicates the cohort median of 219 genes. **E.** Distribution of cell area ($µm^2$). **F.** Nucleus-to-cell area ratio for the subset of 493,881 cells (97.4%) with validated matched nucleus and cell-area geometry. **G.** Correlation between log10 transcript depth and log10 cell area ($µm^2$); bin colour indicates local cell density. **H.** Negative-control assay performance across panel transcripts, blank/control codewords, control probes, and genomic controls, stratified by TMA.

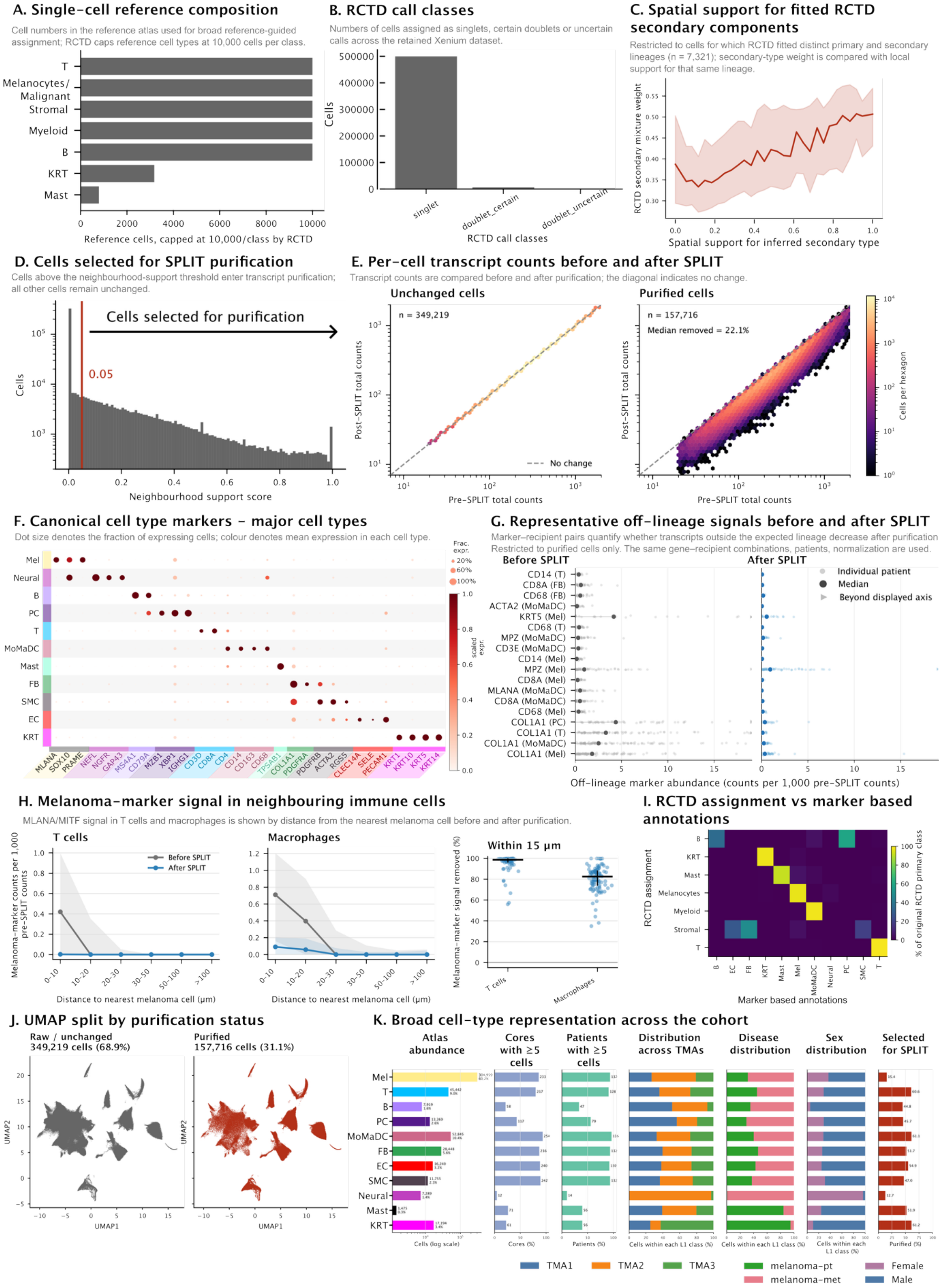


**Supplementary Figure 2. Reference deconvolution, transcript spillover correction, and L1 annotation validation. A.** Composition of the scRNA-seq reference atlas used for RCTD, sub-sampled to a maximum of 10,000 cells per lineage. **B.** Cohort-wide distribution of RCTD call classes: singlet (one dominant reference type), certain doublet (two supported components), and uncertain (ambiguous assignments). **C.** Local spatial support diagnostics for secondary RCTD calls in 7,321 cells from 215 cores; x-axis, same-type neighbourhood support (15 µm); y-axis, fitted secondary weight. **D.** Selection criteria for SPLIT-based purification; 157,716 cells (31.1%) exceeded the 0.05 neighbourhood-composition threshold and underwent transcript removal. **E.** Per-cell transcript counts pre- and post-SPLIT; purified cells showed a median transcript reduction of 22.1%. **F.** Canonical marker expression across the 11 broad cell types post-SPLIT; dot size indicates fraction of expressing cells and colour the mean log1p expression. **G.** Representative off-lineage marker-recipient pairs ranked by total absolute transcript removal. **H.** Distance-resolved removal of the melanoma markers MLANA and MITF in T cells (26,949 cells, 80 patients) and macrophages (27,777 cells, 98 patients). **I.** Correspondence between original RCTD singlets and final L1 annotations; class-wise concordance ranged from 91% to 99%. **J.** UMAP embedding stratified by SPLIT status (raw versus purified). **K.** Cohort recurrence of the 11 broad cell types; core and patient representation use a ≥5-cell rule, with TMA, disease, and sex distributions shown for each lineage.

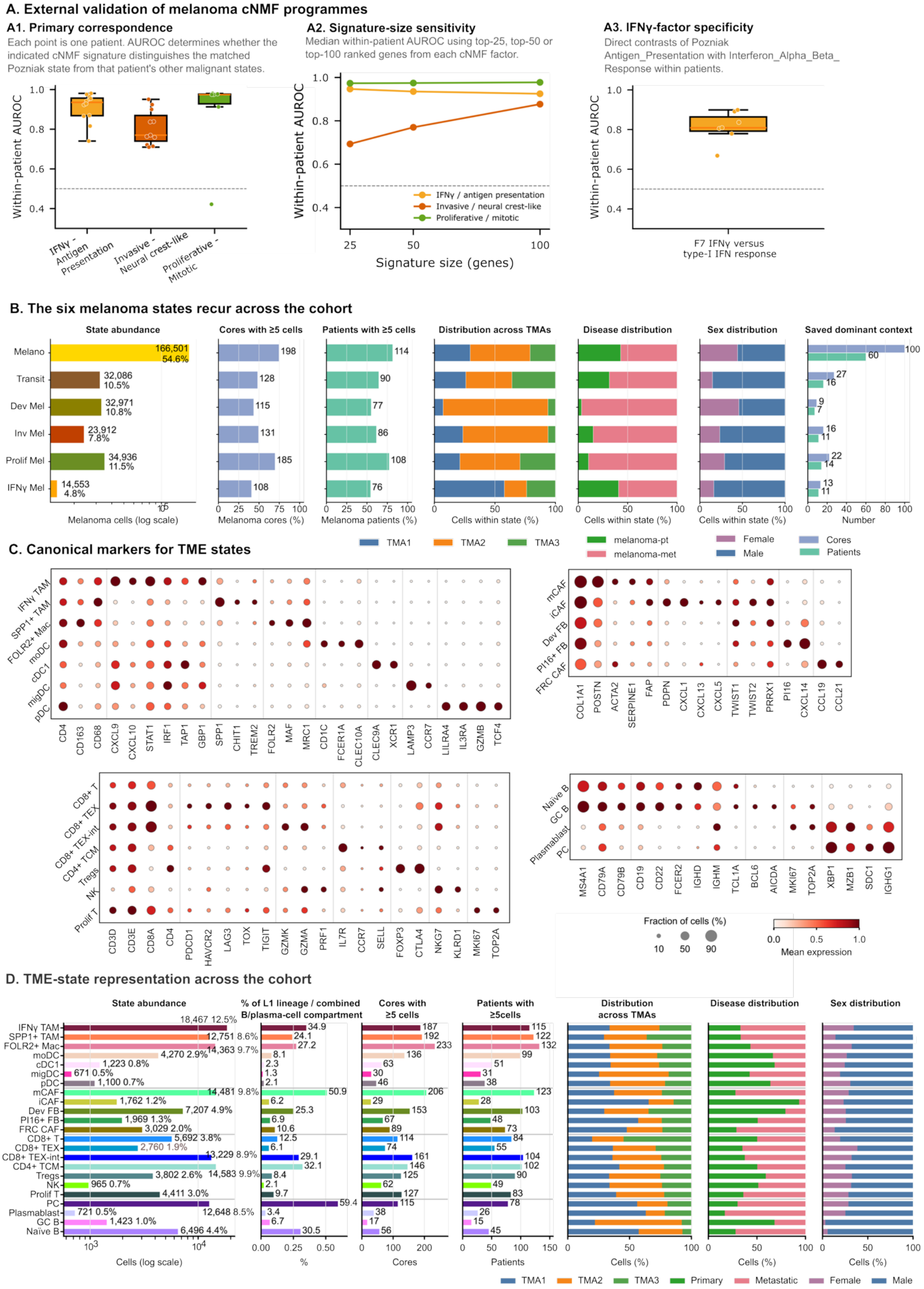


**Supplementary Figure 3. External validation of melanoma states and TME marker genes.** **A.** External validation using the Pozniak malignant-cell atlas. **A1.** Top-50 AUROCs for within-patient one-versus-rest comparisons: IFNγ-response versus Antigen Presentation (median

0.935, n=12 patients), Invasive versus Neural Crest-like (0.770, n=11) and Proliferative versus Mitotic (0.974, n=6). **A2.** Sensitivity to signature size using the top 25, 50 or 100 ranked genes. **A3.** Discrimination of Antigen Presentation from type-I interferon-response states using the IFNγ-response programme (median AUROC 0.809, n=7 patients). **B.** Cohort recurrence of the six melanoma states; core and patient representation use a ≥5-cell rule. 15 Mixed cores and 64 melanoma-sparse cores were excluded from state-specific dominant counts. **C.** Canonical marker expression across refined TME states; dot size indicates the fraction of expressing cells and colour scaled mean expression. **D.** Cohort recurrence of the 23 TME states, showing abundance, parent-lineage representation and distribution across cores, patients and clinical groups.

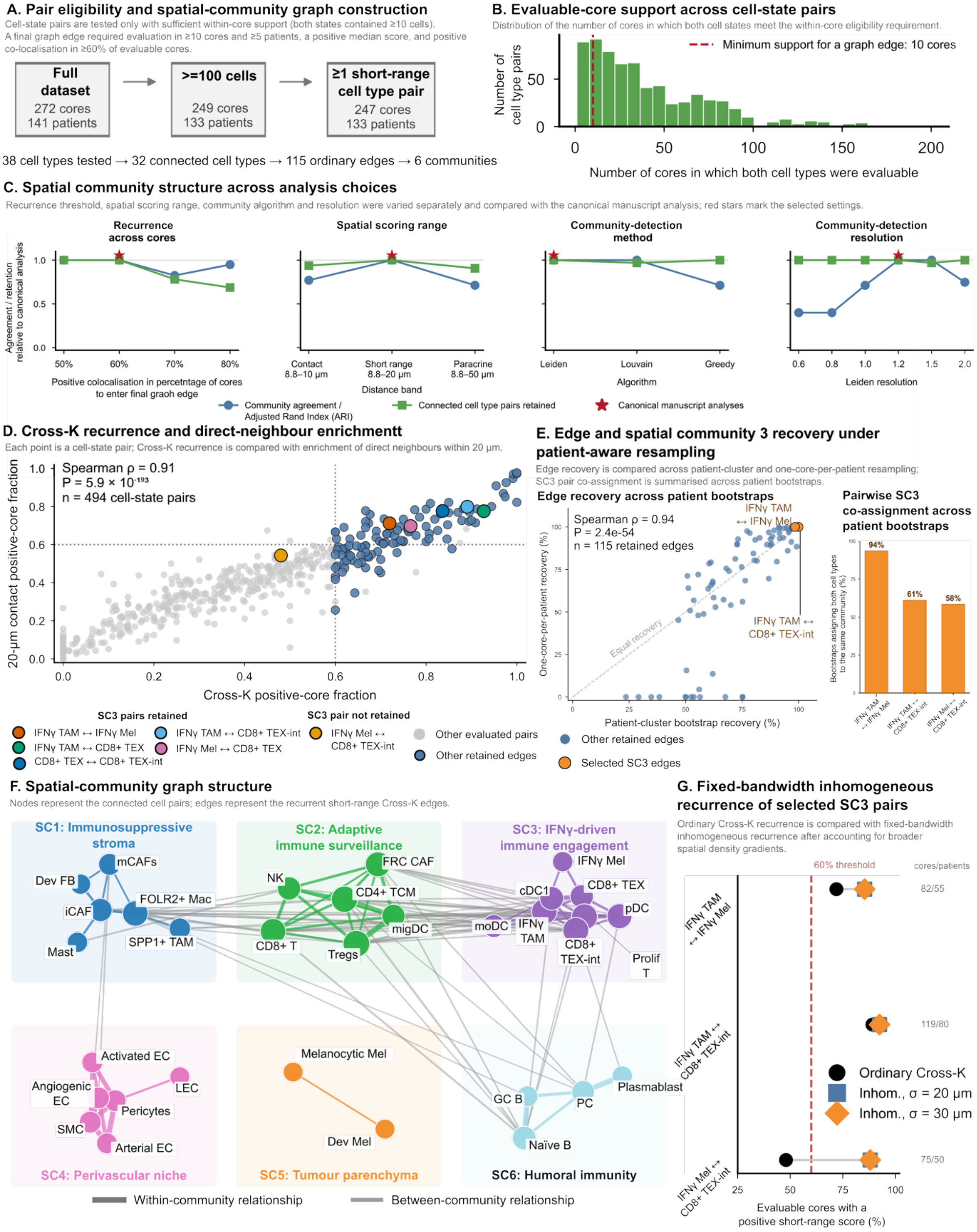


**Supplementary Figure 4. Cross-K co-localisation network robustness and spatial community stability. A.** Overview of recurrent short-range co-localisation and graph construction. The final graph contains 115 retained edges among 32 cell states. **B.** Core-level evaluability across candidate cell pairs; pairs below the prespecified support threshold were treated as non-evaluable. **C.** Stability of graph topology and community membership across recurrence thresholds, spatial scales, and Leiden resolutions; canonical settings are highlighted. **D.** Agreement between recurrent Cross-K co-localisation and directneighbourhood enrichment. **E.** Stability of edge and community structure under patient-level and one-core-per-patient resampling. **F.** Retained recurrent graph showing within- and between-community edges. **G.** Comparison with inhomogeneous Cross-K across alternative density-smoothing bandwidths.

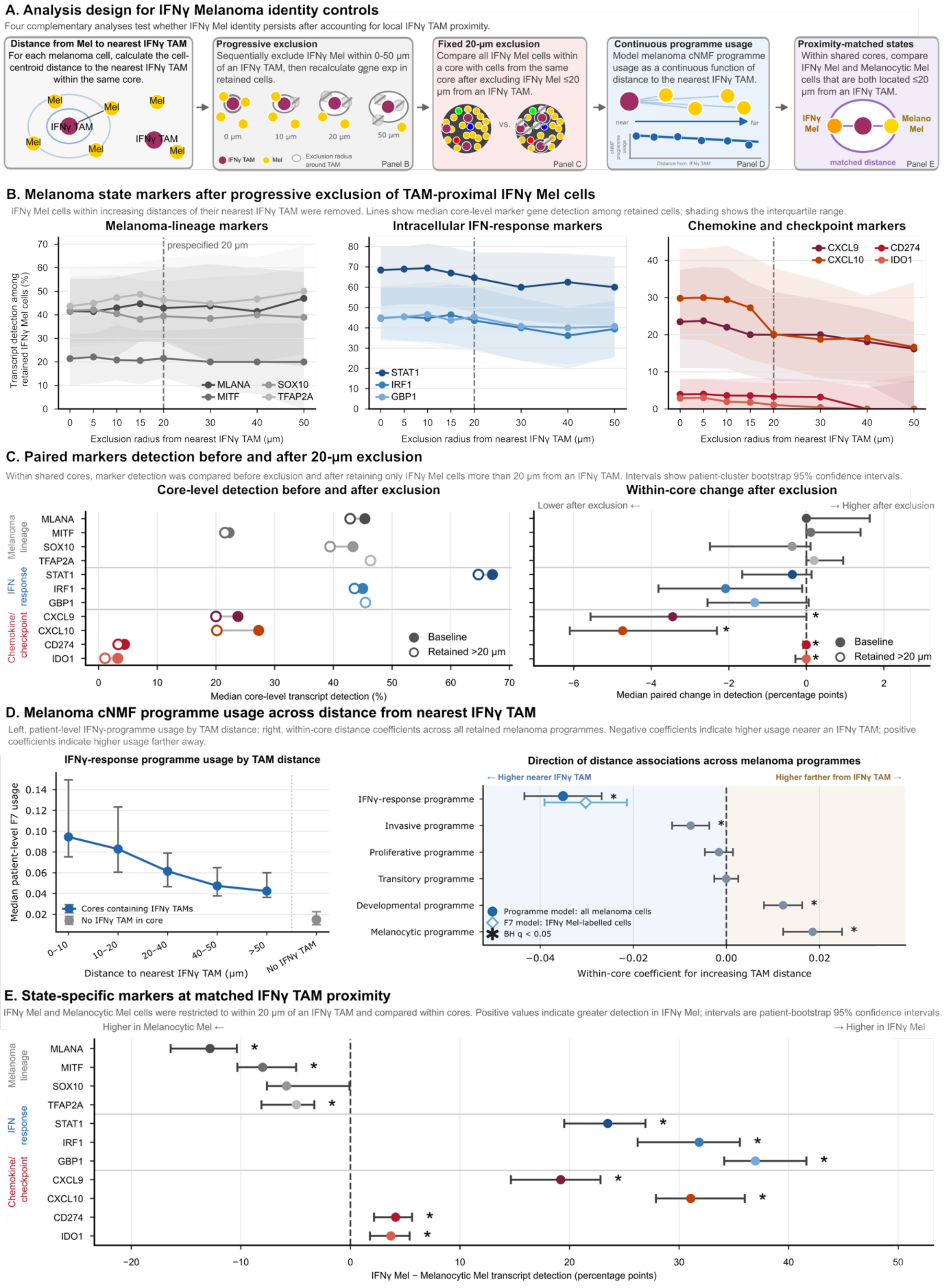


**Supplementary Figure 5. Validation of IFNγ melanoma programme. A.** Analytical framework testing whether the IFNγ Mel phenotype could be explained by proximity to IFNγ TAMs or transcript spillover. **B.** Melanoma-lineage markers, intracellular IFNγ-response genes, and inflammatory outputs after progressively excluding IFNγ Mel cells close to IFNγ

TAMs. **C.** Comparison of all IFNγ Mel cells with those >20 μm from the nearest IFNγ TAM; points show within-core changes with patient-bootstrap confidence intervals. **D.** Relationship between melanoma cNMF programme usage and distance to the nearest IFNγ TAM. **E.** Comparison of IFNγ Mel and Melanocytic Mel cells after restricting both populations to equivalent proximity to IFNγ TAMs. Asterisks denote BH $q<0.05$.

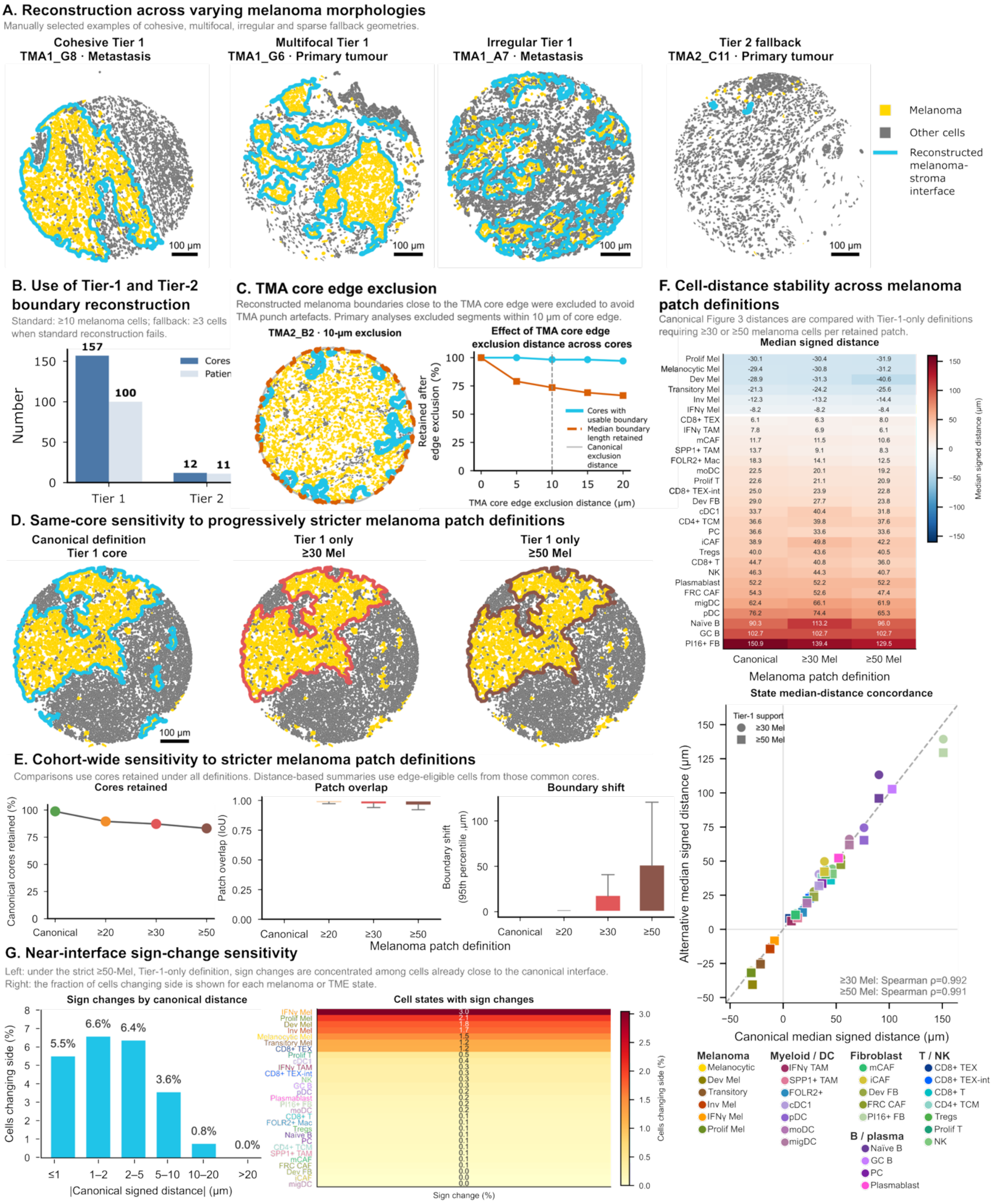


**Supplementary Figure 6. Robustness of the reconstructed tumour–stroma interface. A.** Representative reconstructions spanning cohesive, multifocal, irregular and Tier-2 melanoma geometries. **B.** Reconstruction tier across the 169 interface-eligible cores; 157 used Tier 1 and 12 Tier 2. **C.** Core-rim edge correction and cohort retention across alternative rim exclusions; 10 µm is the canonical value. **D–E.** Same-core and cohort-level stability under stricter Tier-1 melanoma-patch definitions. **F.** Stability of melanoma- and TME-state signed-distance estimates across alternative geometries. **G.** Residual inside/outside classification changes under the strictest reconstruction, stratified by distance from the canonical boundary.

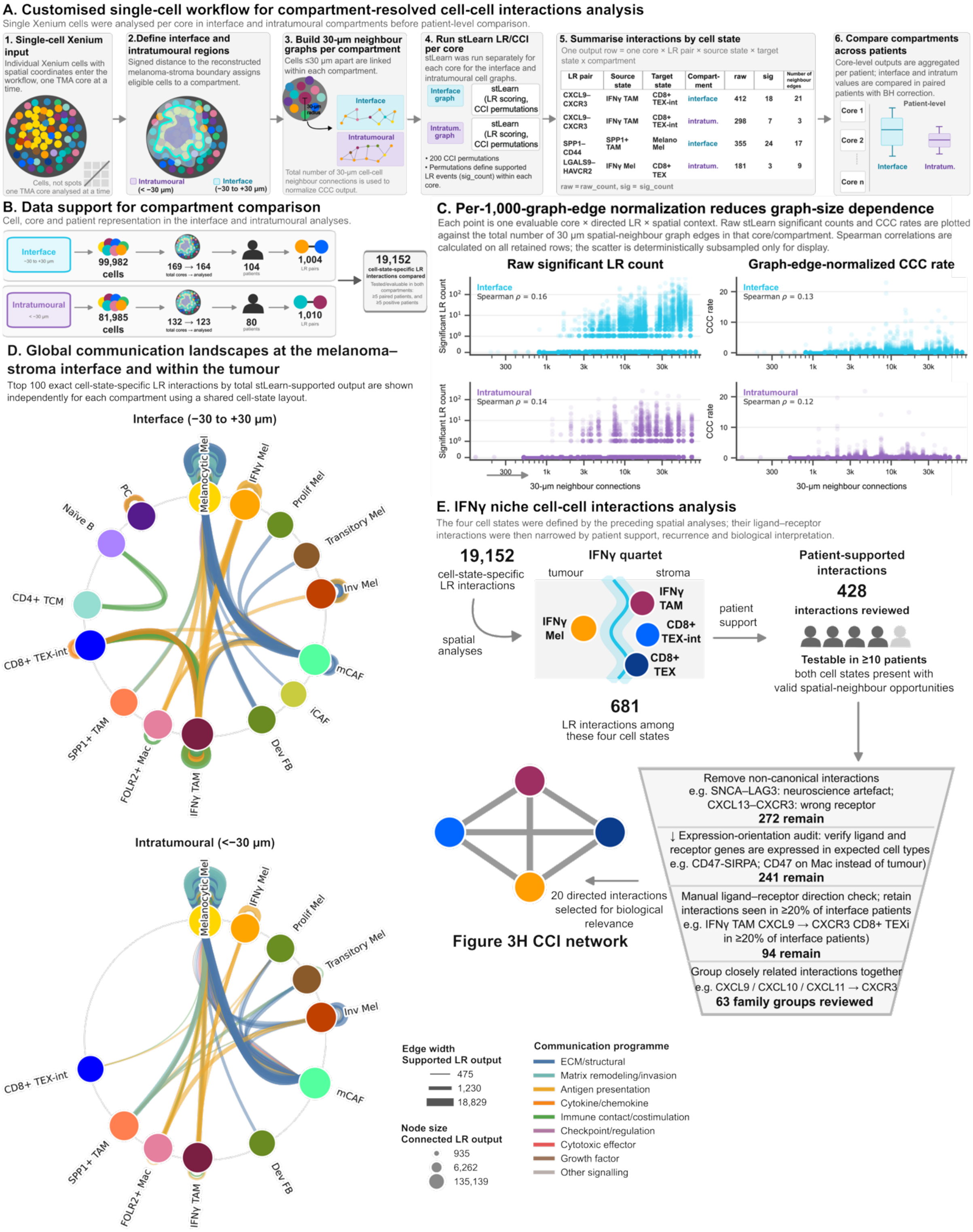



| LR pair | Source state | Target state | Compart-ment | raw | sig | Number of neighbour edges |
|---|---|---|---|---|---|---|
| CXCL9–CXCR3 | IFNγ TAM | CD8+ TEX-int | interface | 412 | 18 | 21 |
| CXCL9–CXCR3 | IFNγ TAM | CD8+ TEX-int | intratum. | 298 | 7 | 3 |
| SPP1–CD44 | SPP1+ TAM | Melano Mel | interface | 355 | 24 | 17 |
| LGALS9–HAVCR2 | IFNγ Mel | CD8+ TEX | intratum. | 181 | 3 | 9 |



**Supplementary Figure 7. Single-cell stLearn analytical framework and compartment-resolved ligand–receptor landscapes. A.** CCC workflow applied separately to interface and intratumoural cells using exact cell-state labels and within-core spatial-neighbour graphs. **B.** Cell, core and ligand–receptor support in the two compartments. **C.** Relationship of raw supported interaction output and graph-edge-normalised communication rate to spatial-neighbour graph size. **D.** Descriptive ligand–receptor landscapes selected independently within the interface and intratumoural compartments. **E.** Prioritisation of interactions among IFNγ Mel, IFNγ TAM, CD8+ TEX-int and CD8+ TEX from the global compartment-resolved analysis. The fixed programme comprises 94 directed interactions, organised into 63 dyad-specific ligand–receptor family groups; 20 representative interactions are displayed in Fig. 3H.

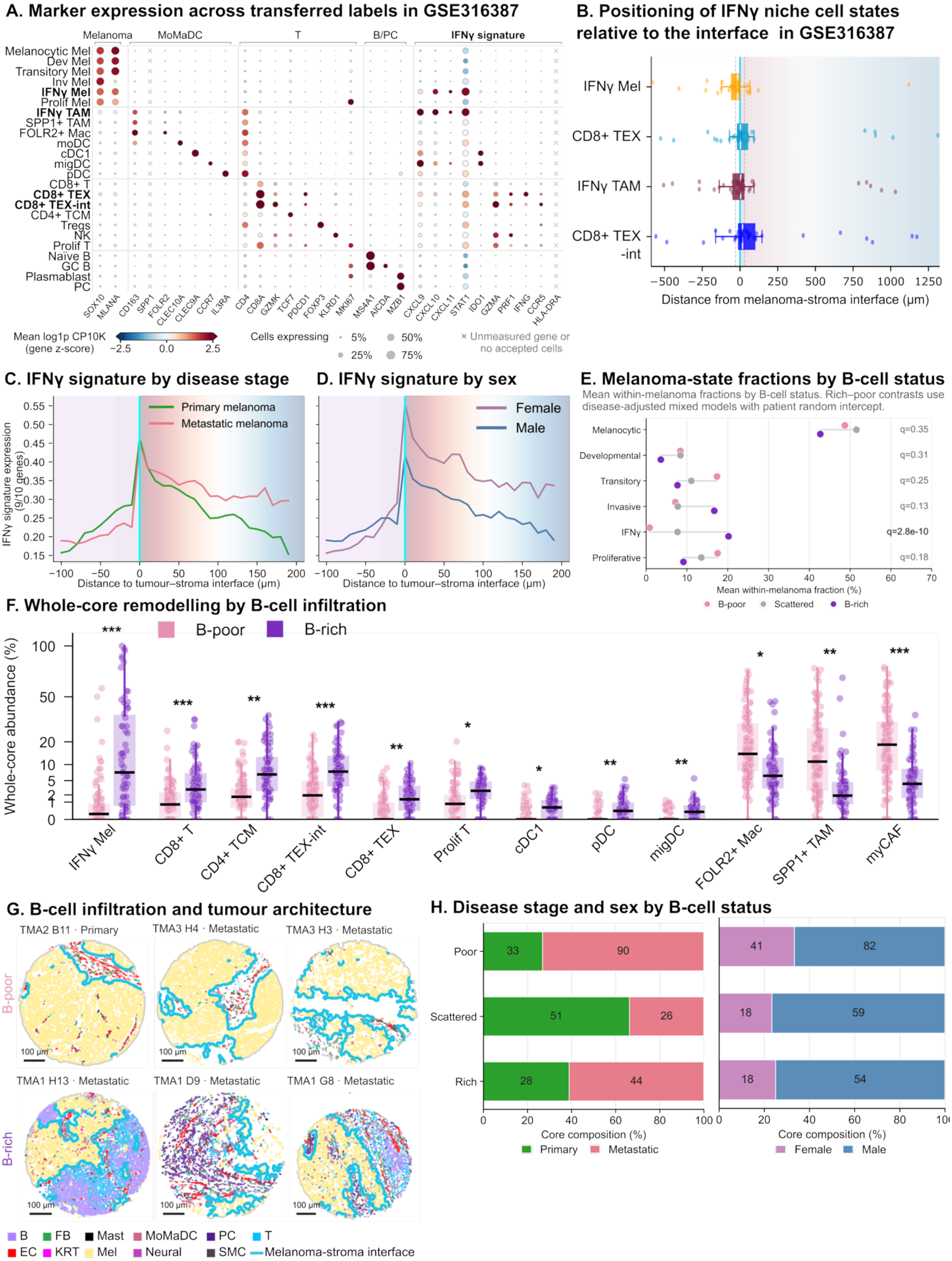


**Supplementary Figure 8. IFNγ niche states recapitulate findings from the discovery cohort in an external dataset, and B-cell infiltration spans diverse tumour architectures and melanoma contexts in the discovery cohort. A.** Canonical marker and IFNγ-signature expression across transferred cell states in the external melanoma. **B.** Signed-distance distributions of the four niche states. Each point represents one core-level median; boxes show medians and interquartile ranges. n=36–38 cores from 26–28 patients per state. **C-D.** The Xenium IFNγ signature comprises the nine measured genes IFNG, PRF1, GZMA, CCR5, CXCL9, CXCL10, CXCL11, IDO1 and STAT1. IFNγ signature profiles across the melanoma–stroma axis by disease stage and sex. **E.** Melanoma-state fractions across B-poor, scattered and B-rich tumours; BH-adjusted B-rich-versus-B-poor effects are shown. **F.** Whole-core cellular composition across B-cell-poor and B-cell-rich contexts. **G.** Representative B-poor and B-rich cores showing the reconstructed interface. **H.** Disease-stage and sex composition across B-status groups.

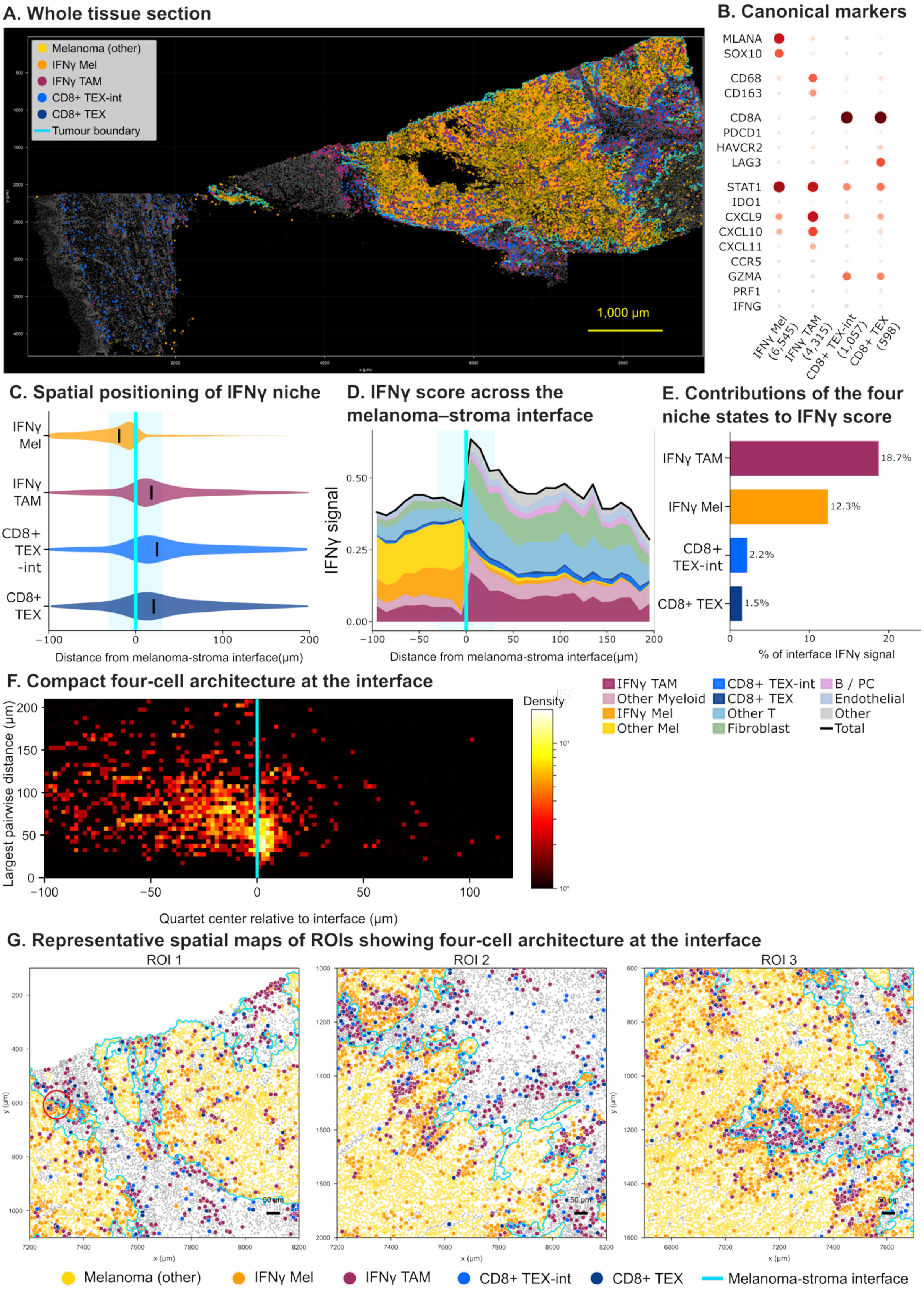


A. Whole tissue section
Melanoma (other)
IFNγ Mel
IFNγ TAM
CD8+ TEX-int
CD8+ TEX
Tumour boundary
1,000 µm
y (µm)
500
1000
1500
2000
2500
3000
3500
4000
2000
4000
6000
8000
x (µm)
B. Canonical markers
MLANA
SOX10
CD68
CD163
CD8A
PDCD1
HAVCR2
LAG3
STAT1
IDO1
CXCL9
CXCL10
CXCL11
CCR5
GZMA
PRF1
IFNG
IFNγ Mel (6,545)
IFNγ TAM (4,315)
CD8+ TEX-int (1,057)
CD8+ TEX (598)
C. Spatial positioning of IFNγ niche
IFNγ Mel
IFNγ TAM
CD8+ TEX -int
CD8+ TEX
−100
0
100
200
Distance from melanoma-stroma interface(µm)
D. IFNγ score across the melanoma–stroma interface
IFNγ signal
0.50
0.25
0.00
−100
−50
0
50
100
150
200
Distance from melanoma-stroma interface(µm)
E. Contributions of the four niche states to IFNγ score
IFNγ TAM 18.7%
IFNγ Mel 12.3%
CD8+ TEX-int 2.2%
CD8+ TEX 1.5%
0
10
20
% of interface IFNγ signal
IFNγ TAM
Other Myeloid
IFNγ Mel
Other Mel
CD8+ TEX-int
CD8+ TEX
Other T
Fibroblast
B / PC
Endothelial
Other
Total
F. Compact four-cell architecture at the interface
Largest pairwise distance (µm)
200
150
100
50
0
−100
−50
0
50
100
Quartet center relative to interface (µm)
Density
$10^1$
$10^0$
G. Representative spatial maps of ROIs showing four-cell architecture at the interface
ROI 1
y (µm)
200
400
600
800
1000
7200
7400
7600
7800
8000
8200
x (µm)
50 µm
ROI 2
1000
1200
1400
1600
1800
2000
7200
7400
7600
7800
8000
8200
x (µm)
50 µm
ROI 3
y (µm)
600
800
1000
1200
1400
1600
6800
7000
7200
7400
7600
x (µm)
50 µm
Melanoma (other)
IFNγ Mel
IFNγ TAM
CD8+ TEX-int
CD8+ TEX
Melanoma-stroma interface

**Supplementary Figure 9. Whole-section spatial organisation and transcriptional contributions of the four-state IFNγ niche. A.** Whole-section spatial map highlighting IFNγ Mel, IFNγ TAM, CD8+ TEX-int and CD8+ TEX cells, with other melanoma cells in yellow and remaining cells in grey. Cyan marks the reconstructed melanoma–stroma interface. Scale bar, 1,000 µm. **B.** Canonical lineage, exhaustion and IFNγ-response marker expression across the four niche states; cell counts are indicated below each state. **C.** Signed-distance distributions of the four states relative to the reconstructed interface. Negative distances indicate melanoma and positive distances stroma; cyan shading denotes the ±30-µm interface zone. **D.** Cellular contributions to the IFNγ signature across the same spatial axis. Coloured areas show contributions from individual states or grouped populations; the black line indicates the total signal. **E.** Percentage of the interface IFNγ signature attributable to each niche state. **F.** Distribution of four-cell configurations according to quartet-centre position relative to the interface and largest pairwise centroid distance. Colour indicates configuration density on a logarithmic scale. **G.** Representative regions showing the local arrangement of the four niche states along the reconstructed interface. Scale bars, 50 µm.

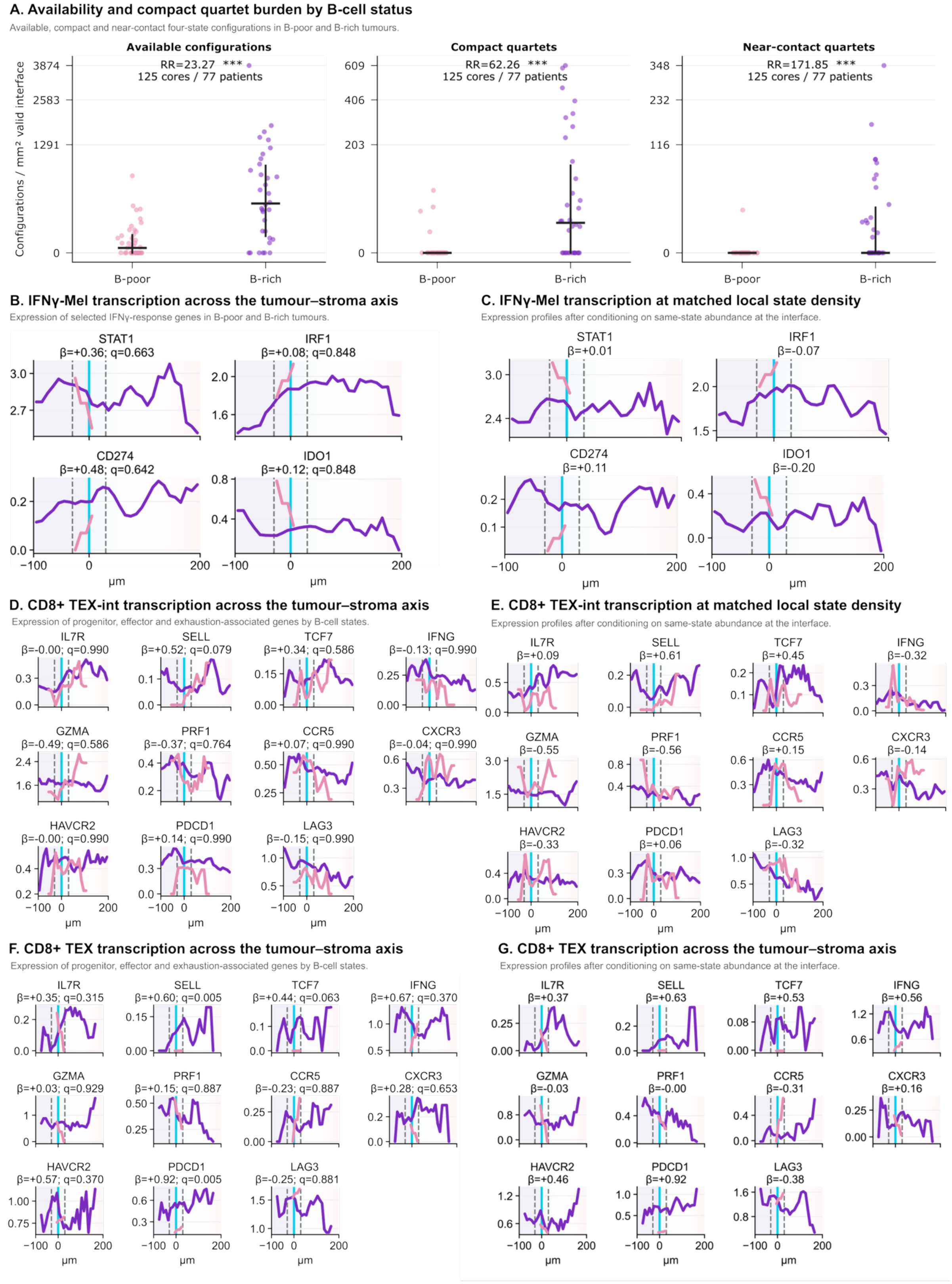



**Supplementary Figure 10. B-status-associated quartets and transcription within the IFNγ-associated niche. A.** Interface-area-normalised burden of available four-state configurations, compact quartets and near-contact quartets in B-poor and B-rich tumours. Points show patient-level descriptive summaries; formal effect estimates are shown alongside. **B.** Expression of selected IFNγ-response genes in IFNγ Mel across the melanoma-stroma interface in B-poor and B-rich tumours. **C.** Corresponding density-conditioned profiles evaluated at matched IFNγ-Mel density. **D-E.** Primary and density-conditioned expression profiles for CD8+ TEX-int. **F-G.** Corresponding profiles for CD8+ TEX.

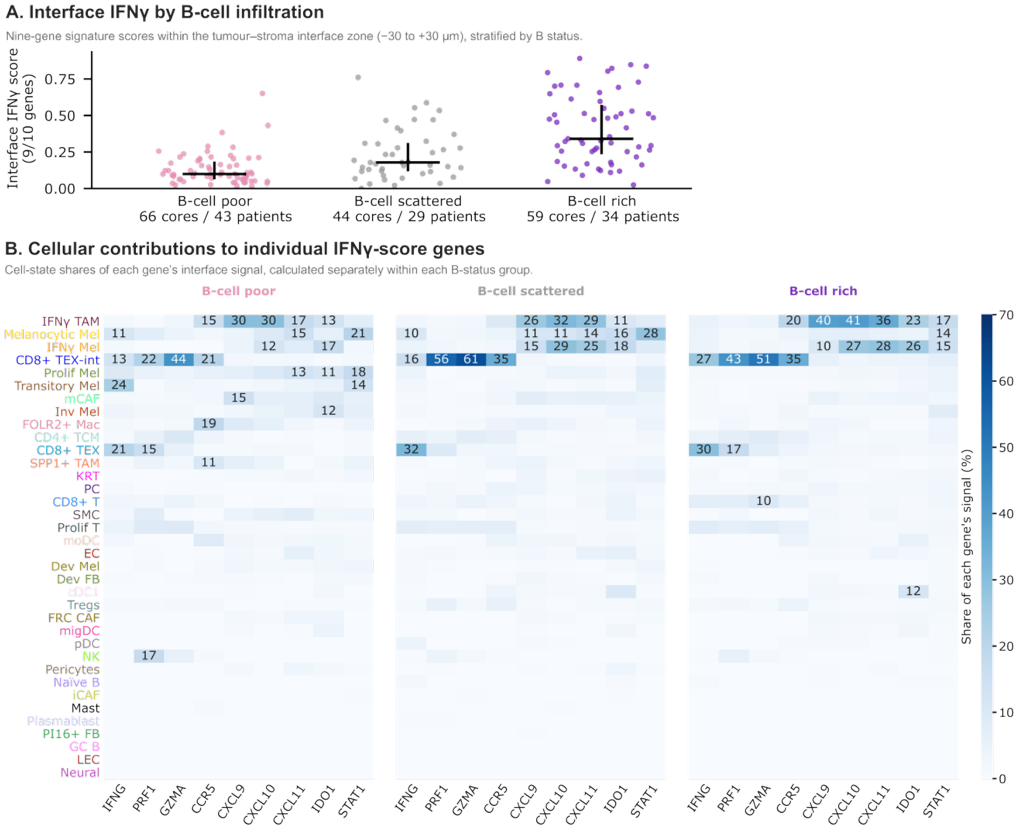


**Supplementary Figure 11. Cellular contributions to the interface IFNγ signature across B-cell infiltration states. A.** Interface-zone IFNγ scores across B-poor, scattered and B-rich tumours; the disease-adjusted ordinal B-status trend is shown. **B.** Cell-state contributions to individual signature genes.

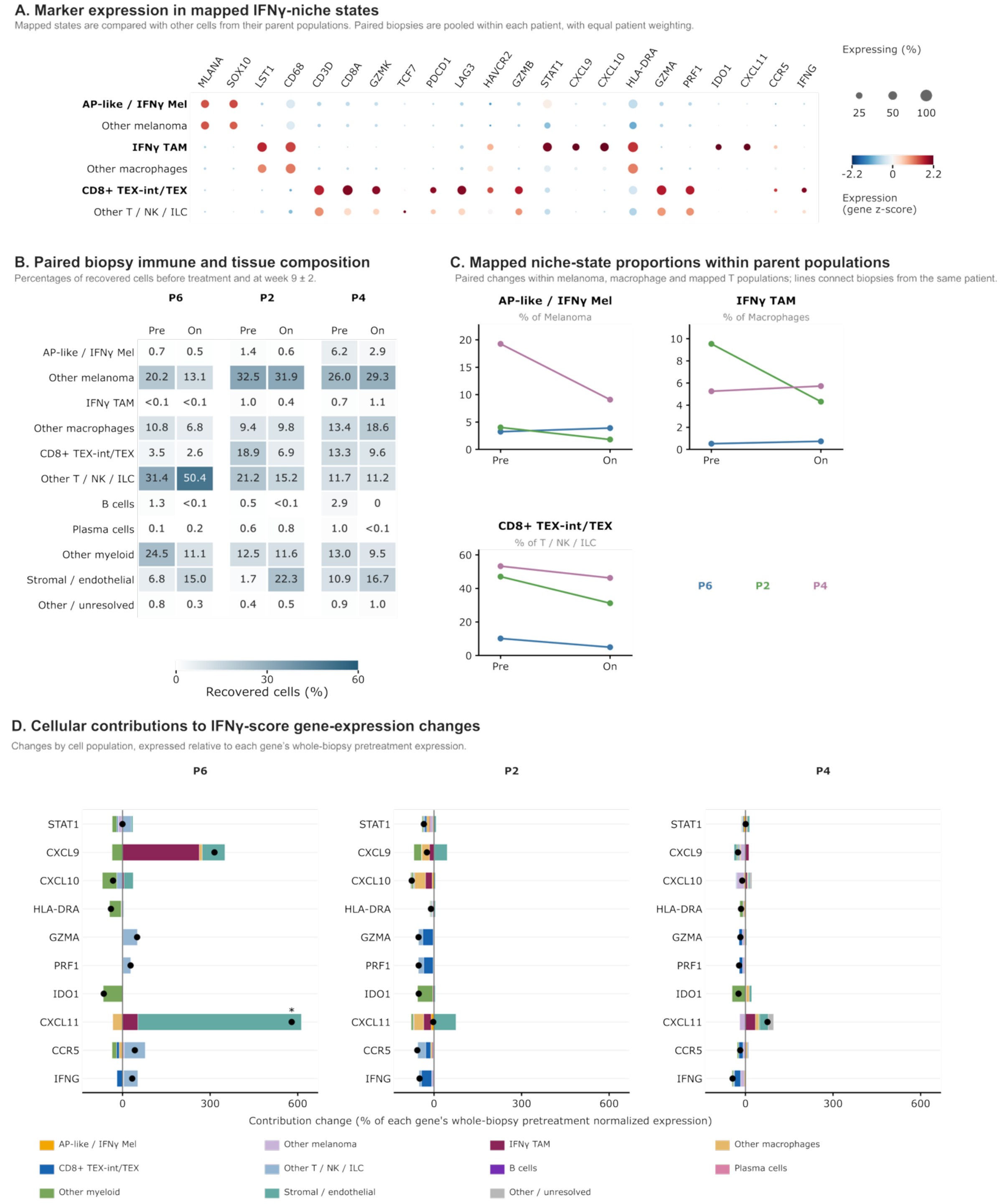


**B. Paired biopsy immune and tissue composition**

Percentages of recovered cells before treatment and at week 9 ± 2.

| | P6 | | P2 | | P4 | |
| --- | --- | --- | --- | --- | --- | --- |
| | Pre | On | Pre | On | Pre | On |
| AP-like / IFNγ Mel | 0.7 | 0.5 | 1.4 | 0.6 | 6.2 | 2.9 |
| Other melanoma | 20.2 | 13.1 | 32.5 | 31.9 | 26.0 | 29.3 |
| IFNγ TAM | <0.1 | <0.1 | 1.0 | 0.4 | 0.7 | 1.1 |
| Other macrophages | 10.8 | 6.8 | 9.4 | 9.8 | 13.4 | 18.6 |
| CD8+ TEX-int/TEX | 3.5 | 2.6 | 18.9 | 6.9 | 13.3 | 9.6 |
| Other T / NK / ILC | 31.4 | 50.4 | 21.2 | 15.2 | 11.7 | 11.2 |
| B cells | 1.3 | <0.1 | 0.5 | <0.1 | 2.9 | 0 |
| Plasma cells | 0.1 | 0.2 | 0.6 | 0.8 | 1.0 | <0.1 |
| Other myeloid | 24.5 | 11.1 | 12.5 | 11.6 | 13.0 | 9.5 |
| Stromal / endothelial | 6.8 | 15.0 | 1.7 | 22.3 | 10.9 | 16.7 |
| Other / unresolved | 0.8 | 0.3 | 0.4 | 0.5 | 0.9 | 1.0 |



**Supplementary Figure 12. Mapped IFNγ-niche states and cellular contributions to transcriptional changes during anti-CD20 treatment. A.** Marker expression in mapped IFNγ Mel, IFNγ TAM, CD8+ TEX-int/CD8+ TEX states, compared with other cells from their respective melanoma, macrophage and T/NK/ILC parent populations. **B.** Immune and tissue composition of each paired biopsy, expressed as percentages of all recovered cells. **C.** Proportions of IFNγ Mel within melanoma, IFNγ TAM within macrophages, and CD8+ TEX-int/CD8+ TEX within T/NK/ILC cells. Coloured lines connect each patient’s paired biopsies. **D.** Cellular contributions to changes in individual IFNγ-signature genes between pretreatment and on-treatment biopsies. Black dots indicate net whole-biopsy gene changes. Asterisks indicate pretreatment whole-biopsy total <10 raw counts.

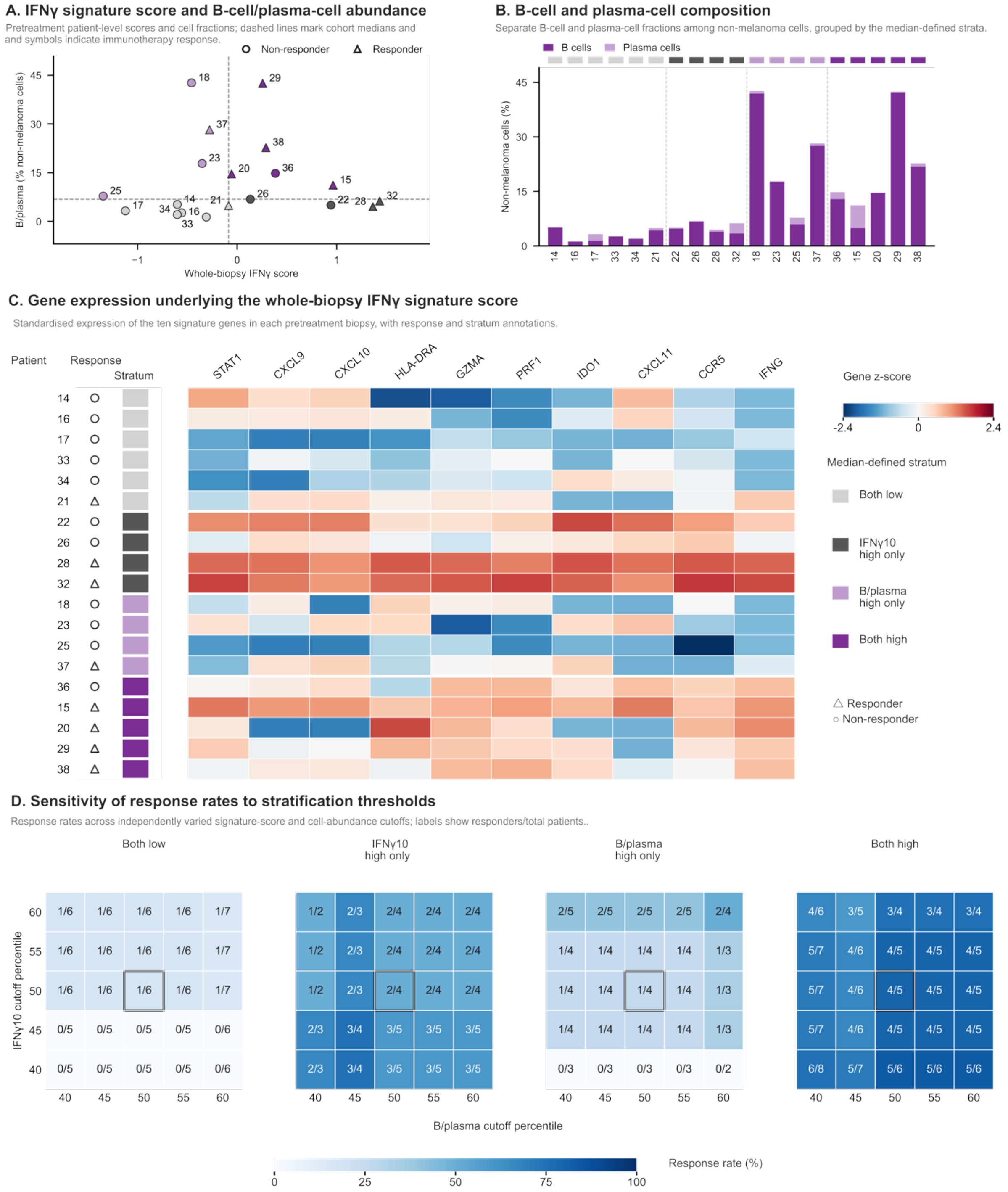


**Supplementary Figure 13. IFNγ signature expression, B-cell/plasma-cell abundance and sensitivity of immunotherapy-response stratification.** Analyses included pretreatment biopsies from 19 patients. **A.** Relationship between the whole-biopsy ten-gene IFNγ signature score and combined B-cell/plasma-cell abundance, expressed as a percentage of non-melanoma cells. **B.** Separate B-cell and plasma-cell fractions among non-melanoma cells for each patient. **C.** Gene expression underlying the whole-biopsy IFNγ signature score. **D.** Sensitivity of stratum-specific response rates to the thresholds defining high IFNγ signature score and high B-cell/plasma-cell abundance.
